# ChronoRegNet links cellular circadian phase to continuous regulatory dynamics in single-cell multiomics

**DOI:** 10.64898/2026.12.07.771900

**Authors:** Lishan Xiao, Hanmo Zhang, Congcong Wang, Kun Gong, Junfang Li, Liang Zhao, Tingyu Zong, Zhibin Wang, Kenneth A. Dyar, Celia Pilar Martinez-Jimenez, Liwei Zhang, Pin Sun

## Abstract

Circadian clocks coordinate daily gene expression, but the temporal behavior of individual regulatory relationships remains difficult to resolve from single-cell snapshots. ChronoRegNet comprises two sequentially linked modules, ClockVAE and CircaGRN, that link cellular circadian phase to continuous transcription factor (TF)–target gene weight functions. ClockVAE integrates paired RNA expression and chromatin-derived gene activity using circular product of experts fusion for ZT-anchored phase refinement. Sampling ZT provides weak supervision during training, while molecular profiles support cell-specific estimates. CircaGRN then learns continuous periodic weight functions within a chromatin-supported candidate network, allowing regulatory strength to be queried at any inferred phase. In simulations, ClockVAE achieved a circular mean absolute error of 0.86 h, compared with 3.19–5.98 h for three comparators. CircaGRN led Global edge recovery at all three selection densities in Simulation 1. Two additional simulations supported conditional weight estimation under different generating patterns, alongside favorable computational requirements. Applied to paired mouse liver single-nucleus RNA–ATAC data, ChronoRegNet identified Light- and Dark-dominant regulatory programs and timing offsets between TF expression and inferred regulatory activity. Together, phase refinement and continuous weight queries support analysis of when candidate relationships are strongest across the circadian cycle.

**Graphical abstract:** ChronoRegNet integrates paired RNA and chromatin profiles for ZT-anchored refinement of cellular circadian phase and continuous regulatory modeling. Its periodic weight functions reveal when candidate transcription factor–target relationships are strongest and how their estimated contributions change throughout the daily cycle, connecting temporal programs to cellular context and guiding biological investigation.

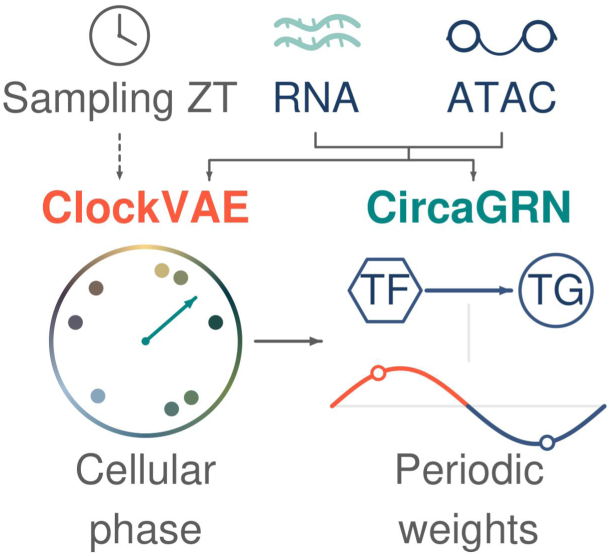

## 1. Introduction

Circadian clocks organize cellular physiology through daily patterns of transcription factor (TF) activity, chromatin state, and gene expression. Mammalian studies have revealed temporal coordination among clock factor binding, chromatin modifications, and transcription across the circadian cycle^[1]^. Across organs, rhythmic TF activity and tissue-dependent chromatin interactions are associated with the timing of gene expression^[2]^. Individual cellular oscillators can also maintain distinct phases within a population^[3]^. These observations motivate a description of circadian regulation that connects each cell’s temporal state with its regulatory relationships. Beyond identifying rhythmic genes, a central question is how the strength of a TF–target gene (TF–TG) relationship depends on cellular phase. Single-cell molecular profiles provide an opportunity to connect these two levels of temporal organization.

Sampling zeitgeber time (ZT) locates a sample within the external light–dark cycle, whereas cellular circadian phase describes the state of an individual molecular oscillator. Cells sampled at the same ZT can therefore occupy different internal phases. Tempo combined rhythmic RNA expression and clock gene priors to estimate these phases with uncertainty, providing a biologically grounded coordinate for studying cellular rhythms^[4]^. CYCLOPS reconstructs circadian ordering across tissue samples^[5]^, whereas Cyclum learns a periodic representation from single-cell expression^[6]^. Nikhat et al. showed how transcriptional noise constrains de novo phase decoding from RNA without using the test cell’s sampling ZT as an anchor. Under their simulation conditions, clear phase separation required approximately 50 genes with low noise and clock-like oscillations^[7]^. This motivates using the temporal information already available in experiments with known sampling ZT. In ZT-anchored phase refinement, sampling ZT anchors the phase coordinate during training, while paired RNA expression and chromatin accessibility help resolve differences in cellular phase around that reference. RNA reports transcriptional output, whereas chromatin accessibility provides a complementary view of the regulatory state that can precede or accompany rhythmic transcription^[1, 8^]. Integrating both molecular measurements with the sampling ZT anchor can therefore provide information about cellular phase beyond the shared sampling label.

Paired RNA sequencing and assay for transposase-accessible chromatin using sequencing (ATAC-seq) measure transcript abundance and accessibility of regulatory regions in the same cells. MultiVI models these complementary measurements in a shared latent space^[9]^. SCENIC+ combines expression, accessibility, and motif information to infer TF–enhancer–target relationships, while LINGER incorporates atlas-scale information into multiomic network inference^[10–11]^. scTFBridge connects shared and modality-associated representations with regulatory inference through a TF-informed generative model^[12]^. These approaches advance multimodal representation and network inference, but do not directly express TF–TG strength as a periodic function of cellular circadian phase^[9–12]^. Other methods address temporal changes in cellular state. scTIE identifies regulatory features associated with predicted state transitions^[13]^, while Dictys and OTVelo characterize changing networks along cellular trajectories^[14–15]^. Their focus on developmental progression motivates a complementary framework for relationships that recur around a daily cycle^[13–15]^. Circadian applications already combine enhancement of cyclic signals with gene regulatory network (GRN) inference in scPrisma and map liver rhythms through single-cell multiomic atlases^[8, 16]^. Linking inferred cellular phase to continuous periodic TF–TG weights would connect these molecular snapshots to the behavior of individual relationships throughout the cycle.

A circadian network model should describe each candidate relationship on a common phase coordinate while preserving continuity between the end and beginning of the daily cycle. The same relationship can then retain its identity as its estimated weight remains approximately constant or changes with phase. Connecting molecular phase estimates to periodic weight functions supports direct comparison of peak timing, amplitude, and regulatory strength throughout the cycle.

Here, we introduce ChronoRegNet, a two-stage framework for ZT-anchored phase refinement and continuous circadian regulatory modeling. ClockVAE integrates RNA expression and ATAC-derived gene activity through circular product of experts (PoE) fusion, with sampling ZT providing weak supervision during training. CircaGRN uses the resulting phase coordinate to fit continuous periodic weight functions within a candidate network supported by chromatin accessibility and TF priors. These functions allow the strength and temporal features of each candidate relationship to be queried at any inferred phase. Simulations and an application to paired mouse liver single-nucleus RNA–ATAC data support its combination of accurate phase refinement, reliable weight estimation, and efficient continuous analysis of circadian regulatory programs^[8]^.

## 2. Methods

### 2.1. ClockVAE module for cellular circadian phase inference

#### 2.1.1. Variational autoencoder architecture and circular latent representation

ClockVAE represents circadian phase on a circular latent space. For each cell, separate encoders for RNA expression and ATAC gene activity estimate the mean direction and concentration of a von Mises distribution^[17]^,

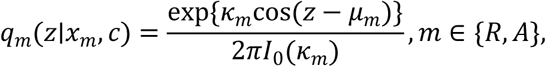

Here, m denotes the RNA or ATAC modality, x_m_ is its input, and z is the circular latent angle. The parameters μ_m_ and κ_m_ are its mean direction and concentration; c denotes cell type(CT), and I₀ is the modified Bessel function of the first kind. Each modality has its own parameters and 16-dimensional CT embedding. The encoder concatenates this embedding with the molecular features and applies fully connected layers of widths 512, 256, and 128, with layer normalization, GELU activation, and dropout of 0.15. Two linear output heads provide a two-coordinate direction vector and a scalar log concentration. The direction is obtained by atan2, and log concentration is clipped to [−4, 2.5]. An optional 8-dimensional condition embedding is available for models with multiple conditions; the analyses reported here used one condition and no parameters for the condition embedding.

The two modality distributions are combined through a gated product of experts^[18]^. With *a* = *sigmoid*(log*κ_A_* − log*κ_R_*), the joint natural parameter vector is

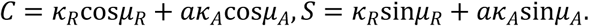

The gate input is detached from gradient propagation. The joint mean direction is *μ_J_* = *atan*2(*S*, *C*). The implementation computes the joint log concentration and concentration with numerical bounds as

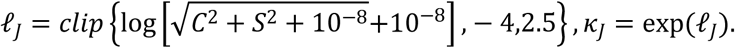

Training uses the following angular reparameterization for differentiable optimization:

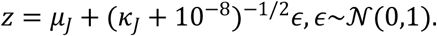

The decoders receive the periodic coordinates (cos*z*,sin*z*) and the CT embedding, apply hidden layers of widths 128, 256, and 512, and use a Softplus output to reconstruct the two modalities. A separate phase prediction head maps the three inputs (cos*z*,sin*z*,*κ_J_*) through hidden layers of widths 128 and 64 to two coordinates (*u*,*v*), giving *θ̂* = *atan*2(*v*, *u*). The phase head uses layer normalization, GELU activation, and dropout of 0.05. The phase head supplies the cellular phase point estimate θ, whereas κJ describes the concentration of the fused circular latent distribution. These quantities jointly inform the circular pooling described in Section 2.2.1.

#### 2.1.2. Model inputs and preprocessing

ClockVAE uses RNA expression, ATAC-derived gene activity, and CT labels aligned by cell. The two molecular modalities share a 2,000-gene feature axis. Seed genes are selected from a predefined catalog of 104 rhythm-associated mouse liver genes^[19]^ using detection in raw RNA counts in at least 1% of the relevant training cells; variance of expression in training cells determines the additional genes needed to complete the panel. Peak–gene assignments aggregate ATAC accessibility into gene activity in the RNA feature order. This encoder panel is distinct from the candidate TF–TG network and the gene axis used by CircaGRN for network fitting.

Feature selection and preprocessing parameters are fitted on training cells and retained for validation and inference. Molecular inputs are normalized by library size and log transformed; the library axis, encoder standardization, and scale of the reconstruction targets depend on the dataset. The procedures for the phase benchmark and mouse liver application are specified in Sections 2.4.2 and 2.5.2, respectively.

#### 2.1.3. Training objective and model selection

The objective combines modality reconstruction, circular latent regularization, sampling ZT weak supervision, modality consistency, and phase dispersion. With *ϕ_i_* = 2*π*ZT*_i_*/24,

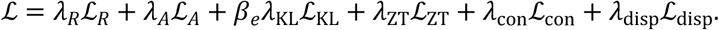

For modality *m*, let 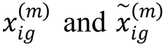 be the minibatch target and reconstruction, and let *M_ig_*^(*m*)^ = **1**[*x_ig_*^(*m*)^ > 0]. The target scale is defined separately from the encoder input for each dataset. Reconstruction loss is calculated independently for RNA and ATAC:

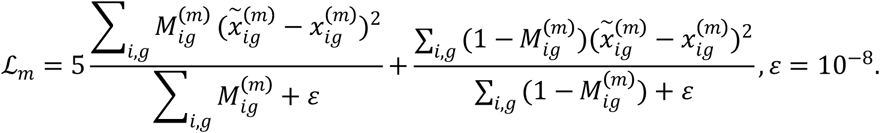

The remaining terms are the KL divergence from a uniform circular prior, the wrapped sampling ZT regression loss, the agreement between modality directions and phase head output, and the dispersion penalty:

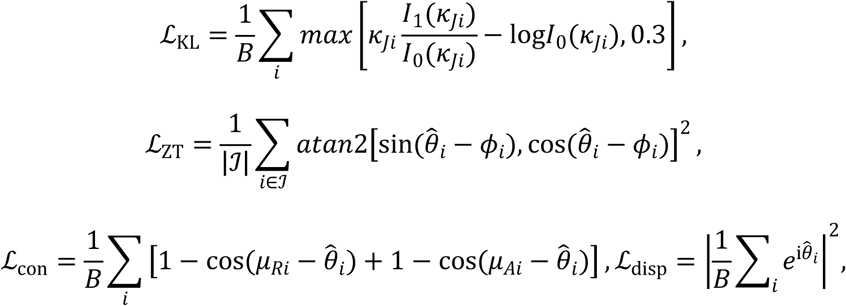

Here, B is minibatch size and I contains cells with an observed sampling ZT label. Cells with missing labels are excluded from the weak supervision term. Subscript i denotes a cell; θ_i_ is the phase head output, *φ*_i_ is the sampling ZT expressed as an angle, μ_Ri_ and μ_Ai_ are the modality mean directions, and κ_Ji_ is the fused latent concentration. I₀ and I₁ are modified Bessel functions of the first kind of orders zero and one. The complex exponential in the dispersion term uses the imaginary unit, which is distinct from the cell index. The sampling ZT label (the sampleZT metadata field) anchors the predicted phase through the wrapped regression loss. The two molecular modalities supply information about deviations at the level of individual cells.

For stable KL evaluation, scaled Bessel functions *I*_0*e*_(*κ*) = *e*^−*κ*^*I*_0_(*κ*) and *I*_1*e*_(*κ*) = *e*^−*κ*^*I*_1_(*κ*) are used, with log*I*_0_(*κ*) = *κ* + log*I*_0*e*_(*κ*) and *I*_1*e*_/*I*_0*e*_ clipped to [0,1 − 10^−6^]. The free bits floor of 0.3 makes the KL gradient zero below that threshold. Using zero-based epoch index e, the KL warm-up factor is

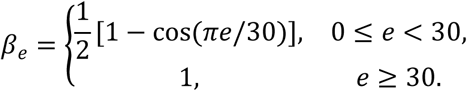

The coefficients (*λ_R_*,*λ_A_*,*λ*_KL_,*λ*_ZT_,*λ*_con_,*λ*_disp_) were (1,0.4,0.1,0.3,0.15,10^−4^), respectively. Changes to the sampling ZT coefficient are stated for the relevant dataset.

AdamW used zero weight decay, batch size 128, a base learning rate of 10⁻⁴, a maximum of 150 epochs, gradient norm clipping at 5, and a model initialization seed set to 42. The learning rate increased from 10⁻⁵ to 10⁻⁴ over 10 epochs and then followed cosine decay to 10⁻⁶. Validation total loss was evaluated every two epochs. Checkpoint selection used the lowest eligible loss after KL warm-up, with a minimum improvement of 10⁻⁴ and early stopping patience of 12 validation evaluations. Training used stochastic latent sampling and dropout; validation used deterministic latent evaluation with the same weighted objective.

To regularize inference with both modalities, the ATAC encoder was omitted with probability 0.1 for each training minibatch. This required the RNA encoder to support the shared latent representation during those updates while both molecular reconstruction objectives remained active. The modality consistency term was omitted for those minibatches. Both modalities were supplied during validation and inference. The modality comparison used the same omission setting (Section 2.4.2).

#### 2.1.4. Phase inference and outputs

At inference, the encoders receive the dataset-specific preprocessed modalities and CT labels. Deterministic evaluation sets *z* = *μ_J_*, and the phase head supplies the final cellular angle. Phase is exported in radians and as ℎ*_i_* = (24*θ̂_i_*/2*π*)*mod*24, together with the joint latent concentration *κ_Ji_* and the original ordered cell identifiers. These aligned point phase estimates and latent concentrations provide the inputs for circular pooling (Section 2.2.1). The prediction interface also supports RNA-only inference through the RNA expert.

### 2.2. Preparation of inputs for the CircaGRN module

#### 2.2.1. Phase-guided RNA pooling

Phase-guided pooling reduces RNA sparsity while retaining a local circadian coordinate for network inference. For each anchor cell, the 30 nearest cells were identified by the shortest circular phase distance on (cos*θ̂_i_*,sin*θ̂_i_*), within the same CT and condition. Raw RNA counts were summed over these neighbors and the anchor, yielding one pooled profile per original cell. Counts, phases, and annotations were first aligned by cell identifier, and the gene axis required for network inference was retained.

For pooling, a von Mises working distribution was centered on each cell’s phase point estimate and assigned its fused latent concentration. With N_i_ denoting the neighborhood including the anchor, the pooled summary was the arithmetic mean of the corresponding first circular moments:

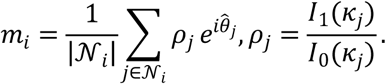

Each summand uses the cell’s fused latent concentration. The pooled direction was *arg*(*m_i_*). The Bessel ratio was evaluated with exponentially scaled functions. For resultant length *r* = |*m_i_*|, an effective pooled concentration was obtained using the following inverse moment approximation:

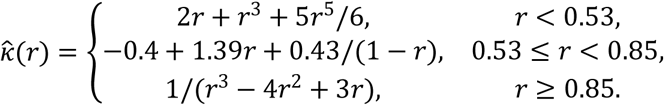

Resultant lengths were bounded to [0,1 − 10^−7^] before inversion, concentrations were bounded below by zero, and phases were wrapped to [0,2*π*). Pooled counts and circular summaries retained a common axis of cell identifiers. For synthetic data, the existing RNA neighborhoods and summed counts were reused, and the circular summaries were calculated from the same neighborhood memberships. The effective pooled concentration reflects both the individual latent concentrations and the agreement among neighboring phase estimates.

#### 2.2.2. Candidate regulatory network construction

##### Regulator catalog and regulatory references

Mouse liver TFs were drawn from the Aerts lab list used by (py)SCENIC and SCENIC+^[10]^ (allTFs_mm.txt). TFs had to occur on the RNA gene axis and be detected in at least 10 wild-type nuclei; 1,412 TFs met these criteria, and 451 had a matched motif. Motif models came from JASPAR 2024 CORE vertebrates^[20]^. Candidate genomic links combined accessible peaks, reference genome sequence, and transcription start site (TSS) annotations. Data processing for the liver application is described in Section 2.5.

##### Motif-supported TF–peak–gene links

FIMO scanned mm10 ATAC peak sequences with a prescan P value threshold of 0.001; motif sites with P ≤ 0.0001 were retained^[21]^. The indicator *B_tp_* encoded a retained motif for TF t in peak p. Peak midpoints were linked to annotated TSSs within 500 kb, with weight *D_pg_* = *exp*( − *d_pg_*/*d*_0_) and d₀ = 100 kb; the strongest link was retained across alternative TSSs of the same gene. Here, d_pg_ is the distance from the peak midpoint to the TSS. A candidate TF–TG relationship therefore required a motif-supported path through a linked accessible peak.

##### Candidate scoring and structural constraints

For CT c, accessibility-supported candidate scores were calculated as

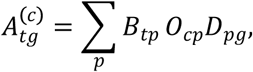

Here, *O_cp_* is peak accessibility normalized to 10,000 ATAC counts per nucleus and averaged across sampling ZT groups within CT c. Only peaks observed in wild-type nuclei contributed to liver candidate support. Self-edges were excluded. For each target, regulators were ranked by support score and at most 20 were retained, with ties resolved by fixed order along the TF axis. The resulting set E_c_ defined the fitted regulatory coefficients. Ordered TF and target names, a sparse binary support matrix, and raw support scores were matched exactly to the expression axes. Accessibility thus defined the regulatory search space, while pooled RNA and circular summaries supplied the fitting observations.

In simulated-region inputs, accessibility was encoded as binary presence, giving *A_tg_* = ∑*_p_ B_tp_* **1**(*O_p_* > 0)*D_pg_*.

### 2.3. CircaGRN module for phase-dependent regulatory network inference

#### 2.3.1. Periodic stochastic regulatory model

The CircaGRN module models expression variation across the circadian cycle through a stochastic regulatory system fitted within each cell-type–condition unit. For target gene *g*, the drift is

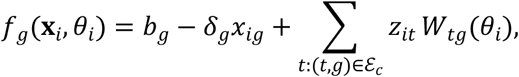

where *x_ig_* is technically adjusted expression, *z_it_* is standardized TF expression, *b_g_* is basal drift and *δ_g_* > 0 is a degradation coefficient. Each candidate edge has a first-harmonic regulatory function,

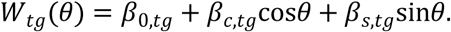

This representation jointly estimates the baseline coefficient and its periodic component, with amplitude 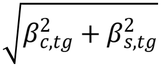. It accommodates both phase-varying and approximately constant regulatory strengths within the candidate network. Expression increments over a forward phase interval *Δθ* are modeled as Gaussian observations with mean *f_g_Δθ* and diffusion variance proportional to *q_g_Δθ*, where *q_g_* > 0. Here, β0,tg is the constant edge weight coefficient, βc,tg and βs,tg are the cosine and sine coefficients, and θ is circular phase.

#### 2.3.2. Observation preprocessing and technical adjustment

CircaGRN used pooled RNA counts, pooled directions and effective concentrations, and CT and batch annotations aligned by cell identifier; the candidate matrix specified the permitted TF–TG coefficients. For pooled count matrix C, library size was *L_i_* = ∑*_g_ C_ig_*, and the transformed observations were *Y_ig_* = log(1 + *C_ig_*) + *η_ig_* with *η_ig_*∼N(0, 0.1^2^), using seed 2026. Percentile limits of 0 and 100 for library size retained all pooled profiles.

The covariate matrix D contained standardized log(1 + *L_i_*) and batch indicators, using the lexicographically first batch as reference. Least squares fitting for each gene included an intercept; covariate contributions were subtracted while retaining the gene intercept, giving 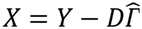. The predictor for TF t was 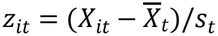, with *s_t_* = *max*{*sd*(*X_t_*), 10^−6^}.

#### 2.3.3. Optimal transport between expression profiles at neighboring phases

Within each CT, optimal transport coupled pooled expression profiles separated by a forward interval of inferred circadian phase. The resulting weighted profile pairs supplied population constraints for fitting the regulatory dynamics. Genes were ranked by variance of adjusted expression, with gene index breaking ties. The first 512 features were centered and standardized; constant features were omitted. Randomized PCA used 16 components, eight oversampling dimensions, one power iteration, and the fitting unit’s seed.

The phase circle was divided into 24 anchor bins. Within each bin, admissible pairs satisfied *M_ij_* = **1**[*Δ_min_* ≤ (*θ_j_* − *θ_i_*)*mod*2*π* ≤ *Δ_max_*], and the transport cost was

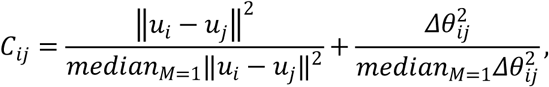

The vector u_i_ is the PCA representation. Median denominators were bounded below by floating-point machine precision. Source marginal mass was uniform, and destination marginal mass was obtained from a feasible reference plan that divided each source’s mass equally over its admissible destinations. Sinkhorn scaling used regularization 0.1, tolerance 10⁻⁶, and at most 1,000 iterations. Up to three destinations with the largest transport mass were retained per source, with destination index breaking mass ties; retained weights were normalized to sum to one. Limits on phase gaps and handling of empty bins are specified for each application.

During fitting, harmonic predictors were constructed from the pooled direction and effective concentration:

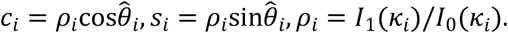

The direction and concentration in these expressions are the pooled summaries defined in Section 2.2.1. The factor ρ_i_ scales the harmonic terms according to the effective pooled concentration, carrying information from the fused latent representation into network fitting.

#### 2.3.4. Parameter estimation

For a retained transition *i* → *j*, let *a_ij_* be its transport weight, *Δx_ijg_* = *x_jg_* − *x_ig_*, and *μ_ijg_* = *f_g_Δθ_ij_*. The residual variance was

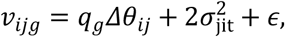

with *σ*_jit_ = 0.1 and *ε* = 10^−6^. The objective combined weighted Gaussian transition likelihood and a group penalty for each edge:

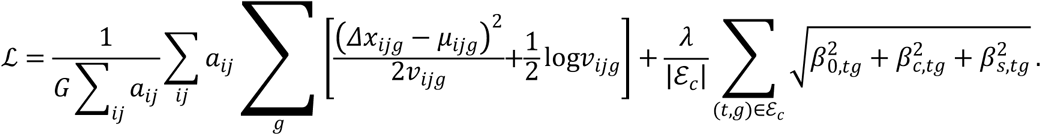

Basal drift and all three edge coefficients were initialized to zero. Degradation was initialized by applying the inverse softplus transform to 0.1. Initial diffusion variance was the variance of the expression differences between paired destination and source profiles for each gene, divided by the mean phase gap and bounded below by 10⁻⁴. During fitting, softplus transforms with floors of 10⁻⁴ and 10⁻⁶ constrained degradation and diffusion, respectively.

Transitions were sampled uniformly with replacement from the N_T_ retained pairs. The gradient likelihood estimate was *N_T_mean*(*a_ij_ℓ_ij_*)/∑*a_ij_*, where l_ij_ is the Gaussian term averaged over genes in the objective. The three coefficients of each edge were regularized together. After each Adam update, the coefficient vector for edge e underwent the proximal step

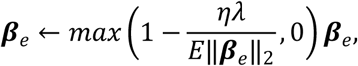

Here, η is the optimizer step size, λ is the coefficient of the group penalty, and E is the fitted candidate edge count; the denominator norm was bounded below by 10⁻²⁰. Models were fitted for 500 epochs with Adam at a learning rate of 0.001, a group penalty of 10, a transition batch size of 256, and gene chunks of 16. The final epoch supplied the primary parameters. Transition likelihood over all data, the group penalty, and edge ranking diagnostics were evaluated after each epoch. In the objective, G denotes the number of target genes and (i,j) indexes retained pseudotransitions.

#### 2.3.5. Continuous edge queries and sparse network extraction

The fitted coefficients permit evaluation of *W_tg_*(*θ*) at any circular phase, with *θ* = 2*π*ℎ/24 for time h in hours. At a specified phase, candidates were ranked by |*W_tg_*(*θ*)| to extract a binary network at the chosen density. The liver analyses presented here used a selection density of 1%; users can adjust the retained proportion. The cycle-wide root mean square (RMS) strength was

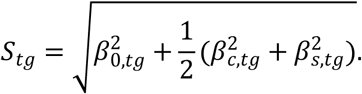

The coefficient archive retained *β*_0_, *β_c_*, *β_s_*, fitted edge indices, TF standard deviations, and gene diffusion variances. In addition to native coefficients, the exporter calculated 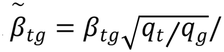*s_t_*, where s_t_ is the TF standard deviation used during fitting and q denotes diffusion variance. The same positive factor was applied to all three coefficients of an edge, preserving its phase dependence. Native and scaled RMS strengths were computed analytically from their respective coefficients. The coefficient scale and selection scope used in each analysis are specified in Sections 2.4 and 2.5.

### 2.4. Benchmark design and evaluation

#### 2.4.1. Synthetic data generation and GT

We assessed sensitivity to the regulatory weight generation mechanism using three settings: the harmonic simulation (Simulation 1), the random phase harmonic simulation (Simulation 2), and the periodic spline simulation (Simulation 3). Each generated paired RNA and ATAC count profiles for 20,000 cells across four CTs, with 5,000 cells per type. All settings used 20,000 genes, 60,000 ATAC regions, and generation seed 42. A static scMultiSim-derived baseline supplied reference expression and accessibility for each CT. Cells retained continuous generating phases and six sampling groups at ZT0, ZT4, ZT8, ZT12, ZT16, and ZT20.

In Simulation 1, each regulatory weight combined an edge-specific baseline with cosine and sine components that varied with circadian phase. The generator exported the coefficient functions and 24 hourly truth snapshots. For target g, the normalization capacity was the sum of the magnitudes of active incoming design weights multiplied by one plus their relative modulation amplitude. Each active edge t→g was scaled by degradation times the floored target reference state, divided by this capacity and the floored regulator reference state. All three design coefficients received the same factor. These effective coefficients supplied both the linear regulatory drift and the exported truth. The drift combined basal expression, a prescribed harmonic clock input, weighted regulator states, and degradation. Degradation was 0.5, the multiplier for design edge strength was 0.1, the floor for the reference state was 0.6931, and the clock input amplitude was 0.35. Fourth-order Runge–Kutta integration used 96 steps per cycle and an eight-cycle reference integration. For each CT, the reference initial state and 31 multiplicatively perturbed states, with Gaussian perturbations on the log scale with SD 0.05, supplied 32 open trajectories over one cycle. Cells were assigned to trajectories within strata defined by CT and sampling ZT and evaluated at their continuous generating phases.

RNA observations were generated from interpolated latent states after Gaussian cell variation with SD 0.05. The expm1-transformed state supplied Poisson intensities bounded to [0, 10^6]. Fixed-depth multinomial sampling used the resulting abundance and feature-specific batch factors. ATAC probabilities combined the static accessibility baseline, batch factors for each feature, and cell-type-specific cosine and sine modifiers obtained by mapping effective target coefficients through the peak–gene links. The ATAC harmonic log fold scale was 0.6. Both modalities retained the registered cell-specific observation depths, with median 3,000 and bounds 500–10,000; SDs of log depth were 0.4 for RNA and 0.5 for ATAC. The two technical batches used feature bias with SD 0.1 and log depth offsets with SD 0.15. Raw integer counts, cell and feature identifiers, sample group labels, generating phases, and coefficient functions were exported on aligned axes.

Simulation 2 retained the first-harmonic waveform family while redistributing the peak timings of dynamic relationships. For each dynamic TF–target pair, one phase offset *φ* was drawn uniformly over [0, 2π) and used across CTs. The weight function was *W*(*θ*) = *β₀* + *A cos*(*θ* − *φ*), where β₀ and A retained the edge-specific baseline and modulation amplitude.

Simulation 3 replaced the cosine with a periodic cubic spline using the same edge-specific phase offsets as Simulation 2. Its weight function was *W*(*θ*) = *β₀* + *A s*((*θ* − *φ*) *mod* 2*π*). The spline s interpolated eight equally spaced knots with values 1, 0.5, −0.5, −1, −0.25, 0.2, 0.5, and 0.25. We centered the spline over one cycle and scaled its root mean square to 1/√2, matching the mean and dynamic RMS of the paired weights from Simulation 2 while allowing higher harmonics.

The two additional settings retained the reference network support, CT-specific activity, per-target scaling, technical observation model, and generation seed. Static weights remained constant. Each setting used its full weight functions in the ODE drift generating RNA and exported them as ground truth; the ATAC observation coefficients were fixed between Simulations 2 and 3. Across all three settings, raw integer RNA counts supplied network inference, and CircaGRN pseudotransitions used a forward phase interval of 1–2 h. Candidate relationships and generating networks were aligned to a common directed, non-self TF–TG universe. Molecular observations and sampling group metadata supplied model inputs, while separately exported generating phases and regulatory functions supplied evaluation references. The three settings were assessed under the common network benchmark framework in Section 2.4.3, with the same topology, ranking, and conditional weight error definitions.

#### 2.4.2. Phase estimation benchmark

We compared ClockVAE with the official implementations of Tempo, Cyclum, and Julia CYCLOPS. The 20,000 simulated cells were partitioned within CT into 10,000 reference training cells and 10,000 development cells using seed 42. The reference training cells supplied the fixed ranking by expression variance used to complete feature panels. From the development cells, we selected nested cohorts of 60, 600, 6,000, and 10,000 cells by stratifying within CT and sampling ZT, using seed 2026. Each larger cohort contained the preceding subset, and all methods were fitted independently at each input size. ClockVAE used a separate internal split stratified by CT with seed 42. Training/validation counts were 31/29, 301/299, 3,001/2,999, and 5,000/5,000, respectively. Algorithm initialization settings are given in **Table 1**.

**Table 1.** Phase estimation comparator settings.

| Method | Molecular input | Fitting and inference settings |
|---|---|---|
| ClockVAE module | Transformed RNA and ATAC-derived features; cell-type labels | Sampling ZT weak supervision; independent fit at each input size; model initialization seed set to 42; internal split as described in Section 2.4.2; inference batch size 512 |
| Tempo | Raw RNA counts and gene names | Official Tempo 0.0.1.dev; native mouse liver acrophase prior; Clock reference at 23 h; maximum 300 epochs and three algorithm rounds; 24 phase grid points; de novo cycler detection; final optimal posterior; seed 2026 |
| Cyclum | Transformed RNA | Official CyclumAutoTune; log1p RNA standardized for each gene; up to three linear dimensions; two hidden layers of width 50; 500-epoch autotuning at learning rate 0.0005 followed by a 100-epoch final fit at learning rate 10<sup>-4</sup>; seed 2026 |
| CYCLOPS | Transformed RNA and gene names | Official CYCLOPS v6_2a in Julia 0.6.4; native getseed and dispersion/SVD preprocessing; coefficient-of-variation range 0.07–0.75; 99th-percentile blunting; SVD retained fraction starting at 0.85 with increments of 0.03 and at most 30 components; 40 autoencoder initializations; seed 2026 |

Tempo used the official mouse liver acrophase prior supplied with its fitting configuration, retained at full numerical precision in the archived configuration. Native relative phases were referenced to Clock at 23 h, and the final optimal posterior supplied phase estimates at each input size. For 10,000 cells, posterior inference used batches of 64 cells with shared sampled gene parameters.

Within each cohort, seed selection used only the corresponding training cells and retained 67, 74, 79, and 79 genes, respectively. Each panel was completed to 2,000 genes using the fixed ranking by expression variance in the reference training cells. RNA counts and ATAC gene activities were each normalized over the selected 2,000-feature axis to 10,000 units per cell and transformed by log(1 + x); the resulting feature selection and transformations were retained for validation and inference. Method inputs, including sampling ZT supervision for ClockVAE, and fitting settings are summarized in Table 1.

To place the methods on a common sampling ZT reference for equitable comparison, one global circular direction and offset were fitted for each method and input cohort using the designated training cells and their sampling ZT. For each direction (+1 or −1), the offset was the angle of the mean residual unit vector between predicted phase and sampling ZT of the training cells. The direction with the larger resultant length was selected. This transformation was then fixed and applied to the complete cohort before comparison with continuous generating phase. Each method retained its native prior settings during fitting.

Phase recovery was evaluated over each complete cohort and summarized by the internal training and validation partitions, CT, sampling ZT, and intersections of CT and sampling ZT. For predicted phase θ_i_ and generating phase θ_i_*, the absolute circular error in hours was

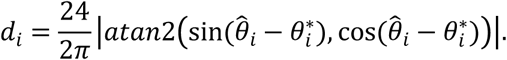

Given errors *d_i_*, circular MAE, RMSE, and MedAE were 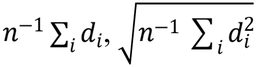, and *median_i_d_i_*, respectively. Circular MAE was the primary endpoint. Accuracy within 2 h was the percentage of cells with error at most 2 h. With predicted and generating phases in radians denoted by α and β, respectively, the trigonometric circular association was

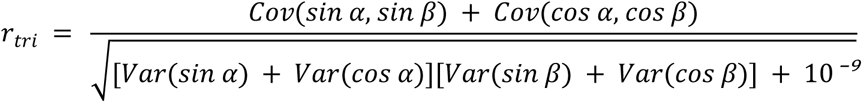

The covariances and variances were calculated over cells with population normalization (division by n). The association was clipped to [−1, 1], with the 10⁻⁹ stabilizer inside the square root. The normalized cumulative error AUC integrated the empirical cumulative distribution of absolute circular error over 0–12 h after rescaling both axes to [0, 1], using left-rectangle integration with no interpolation.

For internal diagnostic review, the Jammalamadaka–Sarma circular correlation was also calculated as

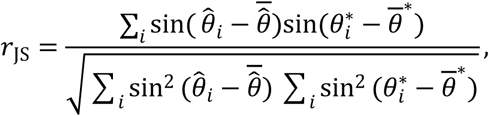

Each bar denotes a circular mean. This diagnostic coefficient was undefined if either mean resultant was below 10⁻¹² or its denominator was at most 10⁻¹². Phase coverage used 24 equal bins and normalized entropy *H* =− ∑*_b_*_:*p_b_*>0_ *p_b_* log*p_b_*/log24, where p_b_ is the observed bin proportion. Within each reported cohort and split, 1,000 bootstrap samples of cells were drawn with replacement within strata defined by CT and sampling ZT, retaining stratum sizes and using resampling seed 2026. Fitted predictions and calibration parameters were held fixed. The 2.5th and 97.5th percentiles of replicate MAEs defined the 95% confidence interval.

The principal phase comparison summarized all 10,000 cells in the largest cohort, comprising 5,000 training and 5,000 internal validation cells. Circular MAE, fitting and inference time, and peak host memory were also evaluated at each complete input size. Computational measurements are defined in Section 2.4.3.

##### Modality and fusion ablation

The modality comparison evaluated RNA-only, RNA–ATAC fusion with fixed equal weights, and gated PoE fusion. The configuration with fixed equal weights retained separate encoders for the two modalities, each producing a 128-dimensional hidden representation. For each cell, the two hidden representations were independently normalized to unit L2 norm and averaged with a fixed RNA:ATAC weight ratio of 1:1. Shared heads mapped the averaged representation to a two-coordinate direction and a scalar log concentration that parameterized the shared circular latent distribution. Both multimodal configurations used an ATAC encoder omission probability of 0.1, sampled independently for each training minibatch. When ATAC was omitted, the RNA encoder remained active, the ATAC decoder and reconstruction target were retained, and the modality consistency term was omitted. Validation used complete RNA and ATAC inputs; RNA-only served as the shared baseline without ATAC omission.

All configurations used the same 20,000-cell dataset, with a fixed split of 10,000 training and 10,000 cells used for development and validation. The shared 2,000-gene panel comprised 79 catalog genes detected in at least 1% of the fixed training cells and 1,921 background genes from the frozen ranking of expression variance in training cells. Each modality was normalized over this selected axis to 10,000 units per cell and log-transformed. Initialization seeds were 42, 2026, and 3407. Encoder and decoder dropout in the hidden layers was 0.15, and phase head dropout was 0.05. The remaining architecture, optimizer, training limits, and rules for checkpoint selection after warm-up followed Section 2.1. RNA-only used RNA reconstruction; multimodal configurations used ATAC reconstruction, modality consistency, and sampling ZT weights of 0.4, 0.15, and 0.3, respectively. For each fitted configuration and initialization, sampling ZT of the training cells determined a global direction and offset that were fixed for validation. Validation circular MAE was reported as the arithmetic mean across the three initializations.

##### Phase refinement across biological concentrations

To evaluate phase refinement across different degrees of phase dispersion within each sampling ZT, we compared three phase estimation settings at four biological concentrations (κbio) spanning 0.2 to 2.0. We varied the concentration of the generating von Mises distribution around the angle corresponding to sampling ZT. Larger κbio gives a narrower distribution of true phases. The generating κbio describes spread across cells and is separate from κJ, which describes the concentration of a cell’s fused latent posterior. ClockVAE (Seed + ZT) used 78 seed genes selected at the 1% reference training detection threshold and 1,922 additional features; ClockVAE (ZT-only) used 2,000 background features. Direct sampling ZT assignment used each validation cell’s sampling ZT as its predicted phase. MAE was evaluated on the complete common validation set (Section 3.3).

#### 2.4.3. Network inference benchmark

Figure 3b summarizes the network benchmark workflow applied to all three simulations. CircaGRN was compared with CellOracle, Dictys, GENIE3, LINGER, and SCODE across the four CTs under Global and ZT-resolved protocols. Global inference used all cells of a CT across sampling ZTs. ZT-resolved evaluation used ZT0, ZT4, ZT8, ZT12, ZT16, and ZT20. CircaGRN supplied its continuous edge functions; CellOracle, Dictys, GENIE3, and LINGER supplied independently fitted networks at each ZT, whereas SCODE supplied its fitted static network at each evaluation time^[22–24]^.

##### Comparator settings and edge recovery

Implementation settings are summarized in **Table 2**.

**Table 2.** Network inference comparator settings.

| Method | Implementation and settings |
|---|---|
| CellOracle | Version 0.20.0; bagged ridge regression with ridge parameter 10 and 20 bags; 50 PCA components; balanced KNN with fraction 0.025; seed 2026. |
| Dictys | Version 1.1.0. The Global fits used the Ornstein–Uhlenbeck model with 4,000 optimization steps, npc=0, seed 2026 and single-precision CUDA execution; nth=1. ZT-resolved outputs were obtained from six independently fitted native networks per cell type. |
| GENIE3 | Version 1.30.0; 1,000 trees; 24 CPU cores; seed 2026. Native outputs were nonnegative regulatory importance scores. |
| LINGER | LingerGRN 1.110; mouse/mm10 scNN workflow; ReLU activation; 200-kb TSS distance; seed 42; 16 CPUs per task. |
| SCODE | Latent dimension 4; 100 iterations per run; 20 replicates; seed 2026; 0-h phase seam. Cells were ordered using Stage 1 point phase estimates, and the replicate networks were combined by their arithmetic mean. |

The LINGER runtime used a local compatibility overlay that supplied the missing seed\_value alias and limited SHAP background sampling to the number of available pseudobulk profiles.

Native outputs were mapped to a common directed regulator–target universe U, with self-edges excluded. Global ranking used the RMS strength over the cycle defined in Section 2.3.5 for CircaGRN, absolute weights for static signed networks, and nonnegative scores for importance-based methods. ZT-resolved ranking used absolute weight independently at each phase. Predictions with positive magnitudes were ordered by decreasing score, with regulator and target names breaking exact ties. At density q, up to ceil(q|U|) edges with positive magnitudes were retained. We compared selection densities of 0.5%, 1%, and 2% under the same evaluation framework; users can adjust the retained proportion.

For true edges G and selected predictions S_q_, recovery metrics were *P* = |*S_q_* ∩ *G*|/|*S_q_*|, *R* = |*S_q_* ∩ *G*|/|*G*|, and *F*_0.1_ = 1.01*PR*/(0.01*P* + *R*). Precision and recall were averaged over the six ZTs before calculating F₀.₁ for each CT. Evaluation over the full ranking processed tied predictions as score groups. Average precision (AP) summed precision multiplied by each recall increment. The normalized partial area under the precision–recall curve (pAUPR) used the same stepwise integration up to recall 0.3, divided by 0.3. Maximum F₀.₁ was taken over score thresholds. The evaluator also calculated the area under the receiver operating characteristic curve (AUROC) from the full ranking. ZT-resolved AP, pAUPR, and maximum F₀.₁ were calculated for each of the six networks and then averaged within CT.

##### Conditional weight fidelity and aggregation

For a target *g* and phase point ℎ, magnitude-normalized true and predicted weights were

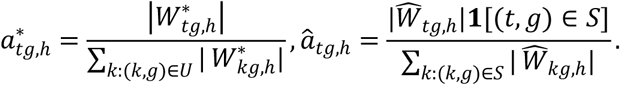

Normalized values with a zero denominator were set to zero. The prediction denominator used the selected sparse network, and the true denominator used the reference weights in the evaluation universe. Errors *Δ_e_*_,ℎ_ = *â_e_*_,ℎ_ − *a_e_*_,ℎ_^∗^ were evaluated for recovered true edges.

Under Global selection, each recovered edge supplied errors at six phase points; MAE, MedAE, and RMSE were calculated over those values for each edge and then averaged over recovered edges within CT. Under ZT-resolved selection, an edge contributed only at ZTs where it was selected and present in the reference network; its errors were summarized before averaging over unique recovered edges. CT summaries received equal weight. An empty recovered set gave an undefined conditional error. For signed methods, an additional calculation retained signs in the numerators with the same denominators based on absolute values.

For each simulation setting, the CircaGRN module used pooled RNA and circular summaries constructed from the point phase estimates and joint latent concentrations of ClockVAE fitted on the corresponding simulated dataset (Section 2.2.1). Generating phases and weights provided evaluation references. Network recovery, performance over the full ranking, and conditional weight errors used the same Global and ZT-resolved definitions and aggregation within each CT described above. Simulation 1 included six methods in both scopes. Global Dictys fitting encountered CUDA out-of-memory errors in Simulations 2 and 3; these Global comparisons therefore included the five methods with available results, while all six methods were included in the ZT-resolved comparisons.

Performance matrices used relative scores and ranks for each metric for display. Radar axes used min–max normalization for each metric, reversing error metrics so that larger radius represented better performance. Precision, recall, and F0.1 are displayed as percentages on the vertical axes of the recovery panels; conditional weight MAE retains its normalized weight units. A gray horizontal reference in comparison bars marked the mean across CTs for the CircaGRN module.

##### Computational resources

Computational cost was characterized by running time, peak host RAM, and peak GPU memory increment. Running time was the elapsed duration of the monitored computation, including its subprocesses. Peak host RAM was the maximum sampled resident memory total of the monitored process tree. GPU memory increment was measured relative to the device baseline recorded before execution. Phase inference measurements included fitting and inference at each input size. Network resources were summarized separately for Global and ZT-resolved analyses. Time was reported in seconds or hours, host RAM in GiB, and GPU memory in MiB, as indicated in the figures.

To characterize how computational demand changes with dataset size, we varied cell and gene counts separately and fitted one pooled CircaGRN model per input scale. The sweep over cell counts used 500, 1,000, 5,000, and 10,000 cells at 2,000 genes; the sweep over gene counts used 500, 1,000, 5,000, and 10,000 genes at 2,000 cells. Cells were selected by nested sampling over the four CTs and 24 one-hour phase strata. Genes were selected by nested ranking by expression variance within TF and non-TF strata, approximately preserving the frozen TF fraction. Sampling and feature selection were independent of network ground truth. Each of the eight tasks used seed 2026.

Scaling tasks used the raw candidate prior matrix, at most 20 TFs per target, ridge penalty 0, group penalty 10, three forward transitions, and a 1–2 h phase interval. Fits used 500 epochs, Adam learning rate 0.001, and batch size 256. Transport used 16 principal components from at most 512 features, 24 anchors, regularization 0.1, tolerance 10⁻⁶, and at most 5,000 iterations. Running time, peak host RAM, and GPU memory increment above the prelaunch baseline on the exclusively used device were recorded. In the sweep over gene counts, retained TF counts were 32, 65, 323, and 646.

### 2.5. Circadian regulatory analysis of mouse liver

#### 2.5.1. Dataset and analysis cohort

The biological analysis used published paired mouse liver single-nucleus RNA–ATAC data from Tong et al^[8]^. RNA and accessibility measurements were matched by cell barcode. The wild-type cohort contained 20,753 nuclei collected at ZT2, ZT6, ZT10, ZT14, ZT18, and ZT22, with seven supplied CT annotations: Hep.PV, Hep.CV, endothelial cells, Kupffer cells, fibroblasts, lymphocytes, and cholangiocytes. These sampling ZT groups provided population snapshots across the cycle. At least 31 nuclei at each of the six sampling ZTs were required for network fitting; five CTs met this criterion and contributed 20,336 nuclei. All seven CTs remained in the complete phase and pooled profile outputs. **Table 3** reports the number of nuclei in each CT and sampling ZT group.

**Table 3.**
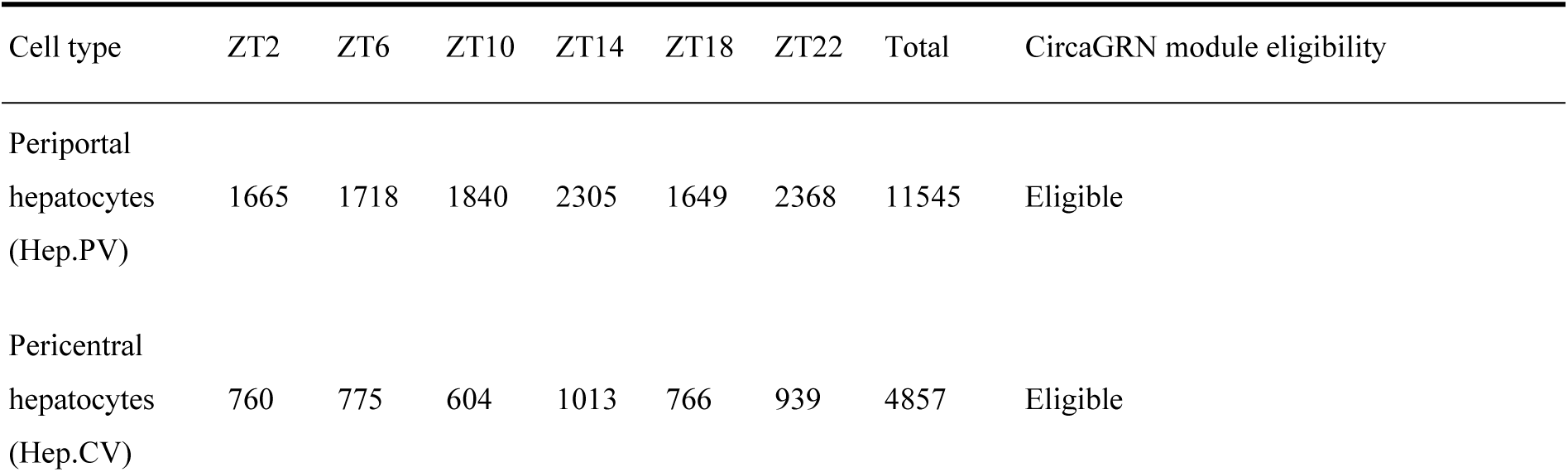
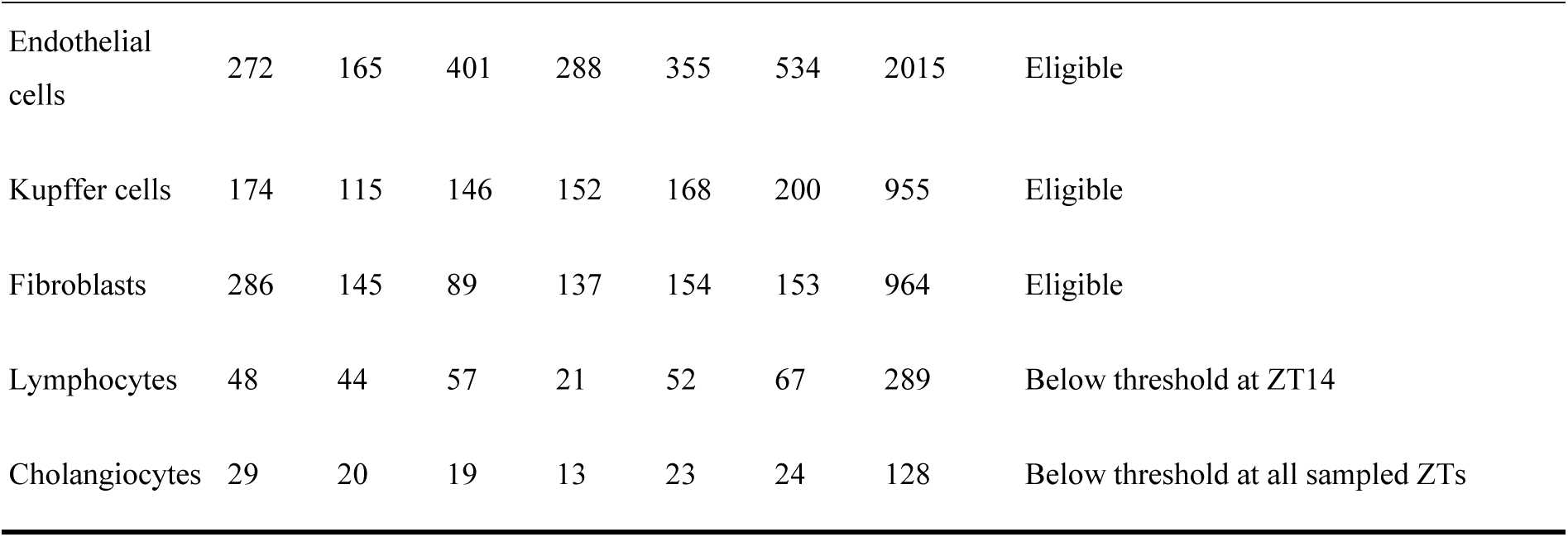
Mouse liver cohort and eligibility for network fitting.

| Cell type | ZT2 | ZT6 | ZT10 | ZT14 | ZT18 | ZT22 | Total | CircaGRN module eligibility |
|---|---|---|---|---|---|---|---|---|
| Periportal hepatocytes (Hep.PV) | 1665 | 1718 | 1840 | 2305 | 1649 | 2368 | 11545 | Eligible |
| Pericentral hepatocytes (Hep.CV) | 760 | 775 | 604 | 1013 | 766 | 939 | 4857 | Eligible |
| Endothelial cells | 272 | 165 | 401 | 288 | 355 | 534 | 2015 | Eligible |
| Kupffer cells | 174 | 115 | 146 | 152 | 168 | 200 | 955 | Eligible |
| Fibroblasts | 286 | 145 | 89 | 137 | 154 | 153 | 964 | Eligible |
| Lymphocytes | 48 | 44 | 57 | 21 | 52 | 67 | 289 | Below threshold at ZT14 |
| Cholangiocytes | 29 | 20 | 19 | 13 | 23 | 24 | 128 | Below threshold at all sampled ZTs |

#### 2.5.2. Mouse liver preprocessing and model application

For the liver application, ClockVAE followed the objective, optimizer, and model selection rules in Section 2.1 with sampling ZT regression weight λZT = 0.1 (the implementation parameter lambda_reg). The selected checkpoint at epoch 133 supplied phases and encoder states for every nucleus.

##### ClockVAE input preparation

A split generated with the random seed set to 42 within strata defined by CT and sampling ZT yielded 10,380 training and 10,373 validation nuclei. Feature selection followed Section 2.1.2. The paired input panel comprised 99 selected seed genes and 1,901 additional variable genes. Additional genes required an mm10 TSS annotation and detection in at least 10 training nuclei; variance ties were resolved by ascending gene name. ATAC gene activity used the peak–TSS links on the same chromosome defined in Section 2.2.2, with 149,332 canonical peaks and 201,200 peak–gene links for this feature axis. For each nucleus and gene, linked peak counts were summed with their link weights and divided by the sum of those weights.

RNA was normalized to 10,000 counts per nucleus using the full 32,245-gene library before feature selection. ATAC gene activity was normalized to 10,000 units over the selected 2,000-gene axis. Both modalities were transformed by log(1 + x), and means and scales for each gene were fitted on training nuclei. Encoder inputs were standardized, while reconstruction targets were the corresponding nonnegative log-transformed values before standardization. During training, targets were recovered as *T_m_* = *X_m_*^enc^*s_m_*^train^ + *μ_m_*^train^. Values below −2 × 10^−6^ were rejected, and only negative floating-point roundoff was clipped to zero. Raw integer RNA counts were retained for pooling.

##### Pooled expression and network fitting

Pooled RNA retained the 16,437-gene network axis, with associated directions and effective concentrations calculated as described in Section 2.2.1. Candidate construction and technical adjustment followed Sections 2.2.2–2.3 using mm10 coordinates and the CellOracle mm10 TSS annotation. In the liver application, transport skipped empty source phase bins and used a forward phase interval of 1–6 h. Model fitting and PCA seeds were 2027, 2028, 2029, 2030, and 2031 for endothelial cells, fibroblasts, Hep.CV, Hep.PV, and Kupffer cells, respectively. Outputs from epoch 500 supplied the subsequent queries and visualizations.

#### 2.5.3. TF regulatory programs and visualization

##### Phase-specific networks and regulatory programs

Program analyses used the scale-corrected coefficients defined in Section 2.3.5, evaluated at 96 evenly spaced phases from 0 to 23.75 h in 0.25 h increments. At each phase, exactly ceil(qE) edges were retained by descending absolute weight, where E is the fitted candidate edge count; fitted edge index broke exact ties. We examined q = 0.005, 0.01, and 0.02; the representative networks and curves shown here use q = 0.01. The cycle-wide retained set was the union over queried phases, and each edge’s retention fraction was the proportion of the 96 phases at which it was selected.

For each edge e, let β_0,e_, β_c,e_, and β_s,e_ denote its scale-corrected coefficients. The first-harmonic amplitude A_e_ followed Section 2.3.1 using these coefficients, and *φ*_e_ = atan2(β_s,e_, β_c,e_) modulo 2π. The two analytic extrema were β_0,e_ + A_e_ at *φ*_e_ and β_0,e_ − A_e_ at *φ*_e_ + π. The extremum with larger absolute weight defined the peak phase; an exact tie selected the extremum at *φ*_e_. Peaks in [8, 20) h defined the Light-dominant program, and peaks in [20, 24) ∪ [0, 8) h defined the Dark-dominant program. The signed weight at the selected extremum was retained separately.

Let S_e_ denote the RMS strength over the cycle from Section 2.3.5, calculated here from scale-corrected coefficients. For TF t, L(t) and D(t) are its cycle-wide retained outgoing edges assigned to the Light- and Dark-dominant programs, respectively. Program strengths were P_t,L_ = Σ_e_∈L(t) S_e_ and P_t,D_ = Σ_e_∈D(t) S_e_. Their sum gave total strength, and contrast was (P_t,L_ − P_t,D_)/(P_t,L_ + P_t,D_). The larger strength determined the dominant mode; an exact tie was assigned to Light dominant. Dominant phase was the argument of the RMS-weighted circular mean of selected extrema in the TF’s dominant program. A TF was eligible for ranking if it had at least one cycle-wide retained outgoing edge.

Six TFs per mode and CT were selected by descending total strength, strength of the dominant program, maximum absolute outgoing weight, and retained outgoing edge count, followed by ascending TF name. Display edges were ordered by descending absolute peak weight, 1% retention fraction, and cycle RMS, followed by ascending TF and target names. Each TF contributed its strongest edge; remaining positions were filled in that order to give 30 representative edges per CT. Curves were evaluated directly from the fitted coefficients. Heatmap rows with a positive maximum were ordered by its analytic phase; curves that remained negative throughout the cycle followed in the order of their minimum phase.

Hep.CV snapshots used the highest- and lowest-strength TFs in each displayed six-TF program group. Two cycle-wide retained outgoing edges per TF were selected by descending cycle RMS, absolute peak weight, and target name. The TF and target nodes defined an induced subnetwork containing all cycle-wide retained relationships among them. This fixed subnetwork was queried at ZT 0 and 4 in the Dark-dominant interval and ZT 12 and 16 in the Light-dominant interval. These snapshot labels denote query positions on the ZT-anchored inferred phase coordinate. Other cell populations used their selected TF/target sets with the same rendering rules for directed edges.

##### Phase distributions, TF expression, and inferred regulatory activity

Plots of phase distributions used a Gaussian kernel on shortest circular phase distance, with 1 h bandwidth within each group defined by CT and sampling ZT. Plots on the unit circle placed each nucleus at its inferred phase using the continuous cyclic phase palette; petal colors distinguished the six sampling ZT groups.

Inferred TF regulatory activity was displayed as log₂(1 + target count), where target count was the number of that TF’s retained outgoing targets in the phase-specific binary network. TF expression was fitted independently from pooled RNA: counts were divided by total pooled library size and multiplied by 10⁶ to obtain CPM, and least squares fitted log(1 + CPM) against [1, cos θ, sin θ, cos 2θ, sin 2θ]. Predictions on the common query grid were truncated below at zero and divided by log 2 for the log₂(CPM + 1) display. Curve values, coefficients, and selected TF/edge lists were retained for figure preparation. The core clock set was Arntl, Clock, Npas2, Nr1d1, Nr1d2, and Rora; the same pooled profiles, grid, and activity definition based on target count were used for these TFs and the data-driven representatives. Numerical exports also retained the mean absolute scale-corrected weight over all fitted outgoing edges.

#### 2.5.4. Independent ChIP-seq support for inferred regulatory relationships

Published mouse liver KLF10 ChIP-seq promoter annotations provided an external reference for inferred hepatocyte relationships. These binding labels were used for post hoc comparison with frozen model outputs and were independent of model construction, fitting, and selection. The reference was Figure 7 source data 1, sheet KLF10_network, from Ruberto et al. (PRJEB40195, ZT9; GRCm38/mm10)^[25]^. The original study assigned binding sites within −10 kb to +1 kb of the transcription start site. We retained entries with reported ChIP enrichment and P values, and matched the gene symbols used as node names to Klf10 targets retained in the Hep.CV and Hep.PV networks, ignoring case. Original enrichment values, P values, and gene annotations were preserved. A distinct TF–target pair was counted once across the two populations, while its occurrence in each population was retained in the source records.

#### 2.5.5. Pathway enrichment

Deduplicated target sets from the Light- and Dark-dominant programs were tested in Gene Ontology Biological Process, KEGG, Reactome, and WikiPathways. For each database, the scoreable background was the candidate set of target genes intersected with the union of annotated genes; each query was intersected with that background. Queries required at least five genes, and terms required 10–500 background genes. Enrichment was assessed separately at edge selection densities of 0.5%, 1%, and 2%.

For background size N, query size n, term size K, and overlap k, the one-sided enrichment P value was Pr[X ≥ k] for X ∼ Hypergeom(N, K, n). Odds ratios used a 0.5 correction in all four cells of the contingency table: OR = [(k + 0.5)(N − K − n + k + 0.5)]/[(n − k + 0.5)(K − k + 0.5)]. Benjamini–Hochberg adjustment was applied separately within each family defined by CT, program, database, and selection density^[26]^. Displayed terms satisfied adjusted q < 0.05, OR > 1, and at least three overlapping targets. The enrichment displays use the 1% target sets and indicate whether displayed terms also remained significant at 0.5% or 2% density.

GO Biological Process used the 26 July 2026 ontology and 5 January 2026 MGI annotation file, with is_a/part_of propagation and exclusion of obsolete terms and annotations qualified by NOT. Mouse KEGG and Reactome annotations and the 10 August 2026 WikiPathways mouse gene sets were mapped to symbols using the NCBI mouse gene information table.

### 2.6. Statistical Analysis

Phase error confidence intervals and resampling procedures are defined in Section 2.4.2. Network benchmark recovery and conditional weight statistics were summarized within CT before aggregation with equal weights across the four CTs, as detailed in Section 2.4.3. Modality comparisons report the arithmetic mean across the three training initializations (Section 2.4.2). The corresponding sections also specify the score thresholds, tie handling, and scopes of the computational measurements.

## 3. Results

### 3.1. ChronoRegNet framework and study design

ChronoRegNet is a two-stage framework that links cellular circadian phase to continuous TF–TG regulatory functions. The ClockVAE module refines phase relative to sampling ZT on a shared 24 h circular coordinate. The molecular encoders integrate paired RNA expression and ATAC-derived gene activity conditioned on CT, and sampling ZT anchors phase through weak supervision during training. These phases define local RNA pooling neighborhoods within CT; ATAC accessibility, TF motifs, and peak–gene links define candidate relationships. The CircaGRN module uses pooled RNA and circular summaries informed by the fused latent concentrations to fit periodic edge weight functions separately for each annotated cell population. The resulting functions preserve continuity around the daily cycle and allow the modeled weight of any candidate relationship to be queried at any phase (Figure 1).

**Figure 1.**
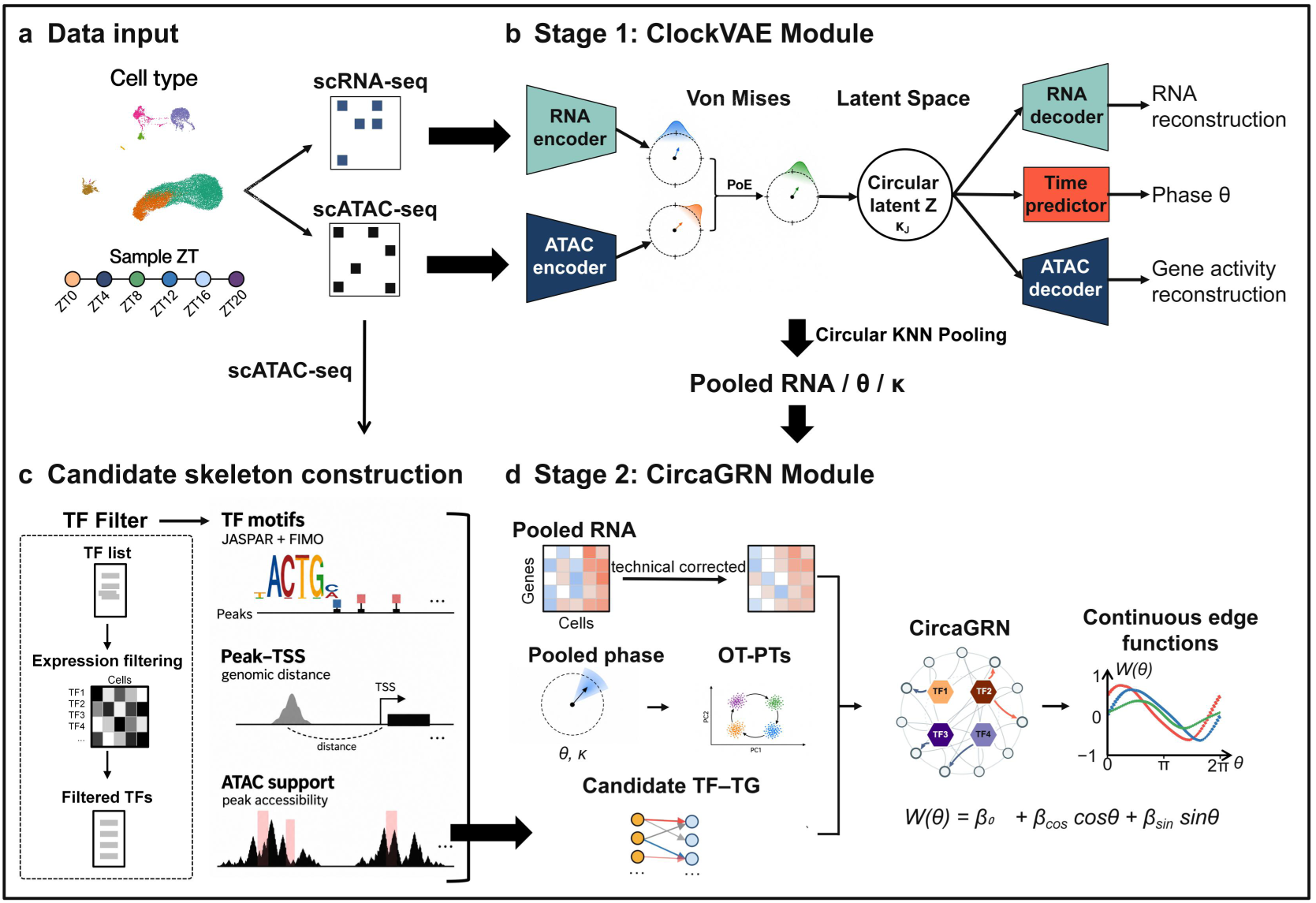
ChronoRegNet workflow. a) Paired molecular inputs, cell type labels and sampling ZT. b) The ClockVAE module provides cellular phase point estimates and joint latent concentrations; circular k-nearest-neighbor (KNN) pooling combines these quantities into pooled phases θ and concentrations κ. c) Chromatin-supported candidate TF–target relationships. d) The CircaGRN module estimates continuous edge weight functions queried across the circadian cycle. Networks and curves are schematic. ATAC, assay for transposase-accessible chromatin; TF, transcription factor; TSS, transcription start site.

We first evaluated phase estimation and network inference separately using paired synthetic RNA and ATAC data with known cellular phases and generating regulatory functions. We then applied the complete workflow to published paired single-nucleus RNA–ATAC data from mouse liver to examine cellular phase, continuous regulatory weights, and phase-associated biological programs^[8]^. Synthetic generation and the benchmark protocols are described in Section 2.4; the liver cohort, preprocessing, and network analyses are described in Section 2.5. This design connected evaluation of the two modules with analysis of phase-associated regulation in the liver dataset.

### 3.2. Phase recovery by ClockVAE

We examined whether the learned representations and phase estimates preserved the temporal structure of the simulated cells. Observation quality, phase coverage, and an example generating network characterized the synthetic input, alongside the RNA encoder embedding and GT phase distributions (Figures S1 and S2a,b). Two-dimensional projections of the molecular inputs and encoder states showed similar circular ordering in the joint representation when colored by GT or predicted phase. The accompanying distributions of circular error and latent concentration summarized errors in point predictions and concentration of the fused representation, respectively (Figure 2a).

In the 10,000-cell phase benchmark, ClockVAE phase distributions more closely followed GT within each CT and sampling ZT group than those of Tempo, Cyclum, and the official Julia implementation of CYCLOPS^[4–6]^ (Figure 2b). ClockVAE predictions clustered near the line of agreement, whereas the other methods showed broader deviations or phase compression; equivalent phases near 0 and 24 h appeared at the circular wraparound (Figure 2c). Circular mean absolute error (MAE) was 0.86 h for the ClockVAE module, compared with 3.19 h, 5.98 h, and 5.90 h for Tempo, Cyclum, and CYCLOPS, respectively. Its median absolute error (MedAE) was 0.72 h, its root mean square error (RMSE) was 1.11 h, and its circular correlation was 0.96; 94.3% of cells fell within the 2 h error threshold (Figure 2d). Its circular absolute errors were concentrated at smaller values, whereas the three comparators showed broader distributions (Figure 2e). Its cumulative error curve rose rapidly at small errors, with a normalized 0–12 h area under the curve of 0.928 (Figure 2f). The stratified bootstrap 95% interval for the overall ClockVAE module MAE was 0.848–0.874 h.

Across the four CTs, ClockVAE achieved 93.2–95.6% accuracy within 2 h, with circular correlation also summarized by CT (Figure S2c,d). Its circular MAE ranged from 0.834 to 0.889 h, compared with 2.801–3.621 h for Tempo and approximately 6 h for Cyclum and CYCLOPS; complementary views summarized phase distributions, predicted versus GT phase, cumulative errors, circular phase patterns, and error densities (Figure S3a–e).

We also assessed how the number of input cells affected phase recovery. Across the four input sizes, ClockVAE module MAE was 4.125 h at 60 cells, 1.946 h at 600 cells, 0.789 h at 6,000 cells, and 0.861 h at 10,000 cells. Tempo MAE changed from 3.926 to 3.195 h between the smallest and largest cohorts, while Cyclum and CYCLOPS errors were approximately 6 h at 6,000 and 10,000 cells. Combined fitting and inference time and peak host memory were recorded for each method’s CPU or GPU workflow (Figure S3f). Together, the aggregate and CT-resolved comparisons supported the phase-recovery advantage of ClockVAE in this benchmark.

### 3.3. Molecular information improves phase refinement

We then asked whether integrating RNA and ATAC improved phase refinement. In the matched 20,000-cell modality comparison, RNA-only inference, RNA–ATAC fusion with fixed equal weights, and gated PoE yielded mean validation circular MAEs of 1.134, 1.004, and 0.844 h across three initializations, respectively. Gated PoE reduced mean MAE by approximately 25.6% relative to RNA-only and yielded the lowest mean error among the three configurations.

A separate comparison tested the contribution of selected rhythmic genes to phase refinement across biological concentrations. ClockVAE (Seed + ZT) had the lowest MAE at κbio = 0.8, 1.6, and 2.0. At κbio = 1.6, its MAE was 1.314 h, compared with 2.086 h for ClockVAE (ZT-only) and 2.977 h for direct sampling ZT assignment (Figure 2g). The 0.772 h improvement over the trained model using background molecular features was the largest observed difference between the two ClockVAE settings (Figure 2h). At κbio = 2.0, both trained models achieved MAEs of approximately 1.3 h, compared with approximately 2.6 h for direct sampling ZT assignment. At κbio = 0.2, the three approaches had similar MAEs of approximately 5.6 h (Figure 2g,h). Thus, molecular observations improved phase refinement beyond direct sampling ZT assignment at the higher evaluated concentrations.

**Figure 2.**
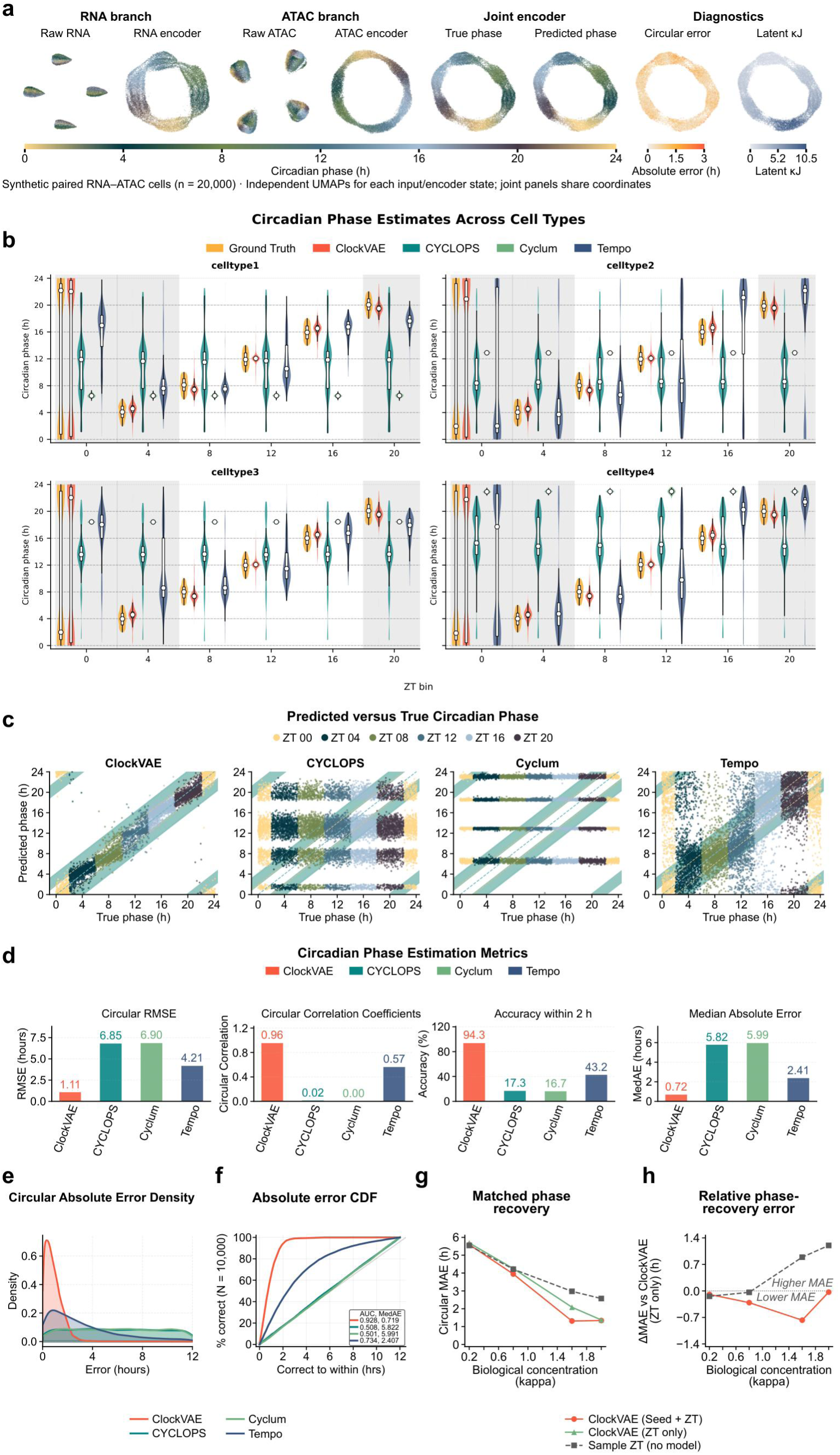
Phase recovery by the ClockVAE module, Tempo, Cyclum and CYCLOPS. a) UMAP views of molecular inputs, encoder states and the joint representation, colored by phase, circular error or joint latent concentration κ (20,000 cells). b) True and predicted phase distributions across six sampling ZTs and four CTs. Violin widths denote density; points, medians; boxes, interquartile ranges (IQRs); whiskers, 1.5-IQR bounds within the observed range. Gray shading marks ZT20–ZT8. c) Predicted versus GT phase, colored by sampling ZT; bands mark circular errors within 2 h and between 2 and 4 h. d) Summary phase metrics. e) Circular error densities. f) Cumulative circular error curves and normalized 0–12 h AUC. Panels b–f include all 10,000 comparison cells. g) Circular MAE across the evaluated biological concentrations κbio spanning 0.2–2.0 for ClockVAE (Seed + ZT), ClockVAE (ZT-only), and direct sampling ZT assignment. h) MAE difference from ClockVAE (ZT-only) for Seed + ZT and direct sampling ZT assignment. The dotted zero line denotes equal MAE; values below zero indicate lower error and values above zero indicate higher error than ClockVAE (ZT-only).

Numerical values are provided in Source Data. CT, cell type; GT, ground truth; RMSE, root mean square error; MedAE, median absolute error; AUC, area under the curve.

### 3.4. CircaGRN performance in simulated networks

Network inference was evaluated through method capabilities, prediction performance, and computational requirements under a common benchmark workflow (Figure 3a,b). The Simulation 1 comparison included CircaGRN, CellOracle, Dictys, GENIE3, LINGER, and SCODE^[11, 14, 22–24]^ (Figure 3c–g). CircaGRN ranked first for Global precision, recall, and F0.1 at each of the three selection densities. Mean Global precision was 0.485%, 0.465%, and 0.508%, and mean recall was 0.497%, 0.955%, and 2.084% at selection densities of 0.5%, 1%, and 2%, respectively. For conditional weight MAE, MedAE, and RMSE, it ranked first or second at every Global density and achieved the lowest values for all three errors at 0.5%, with a mean MAE of 0.115. Complete rankings and precision–recall profiles complemented the comparisons across scopes and selection densities (Figures 3c,f, S4a,b and S4d,e).

**Figure 3.**
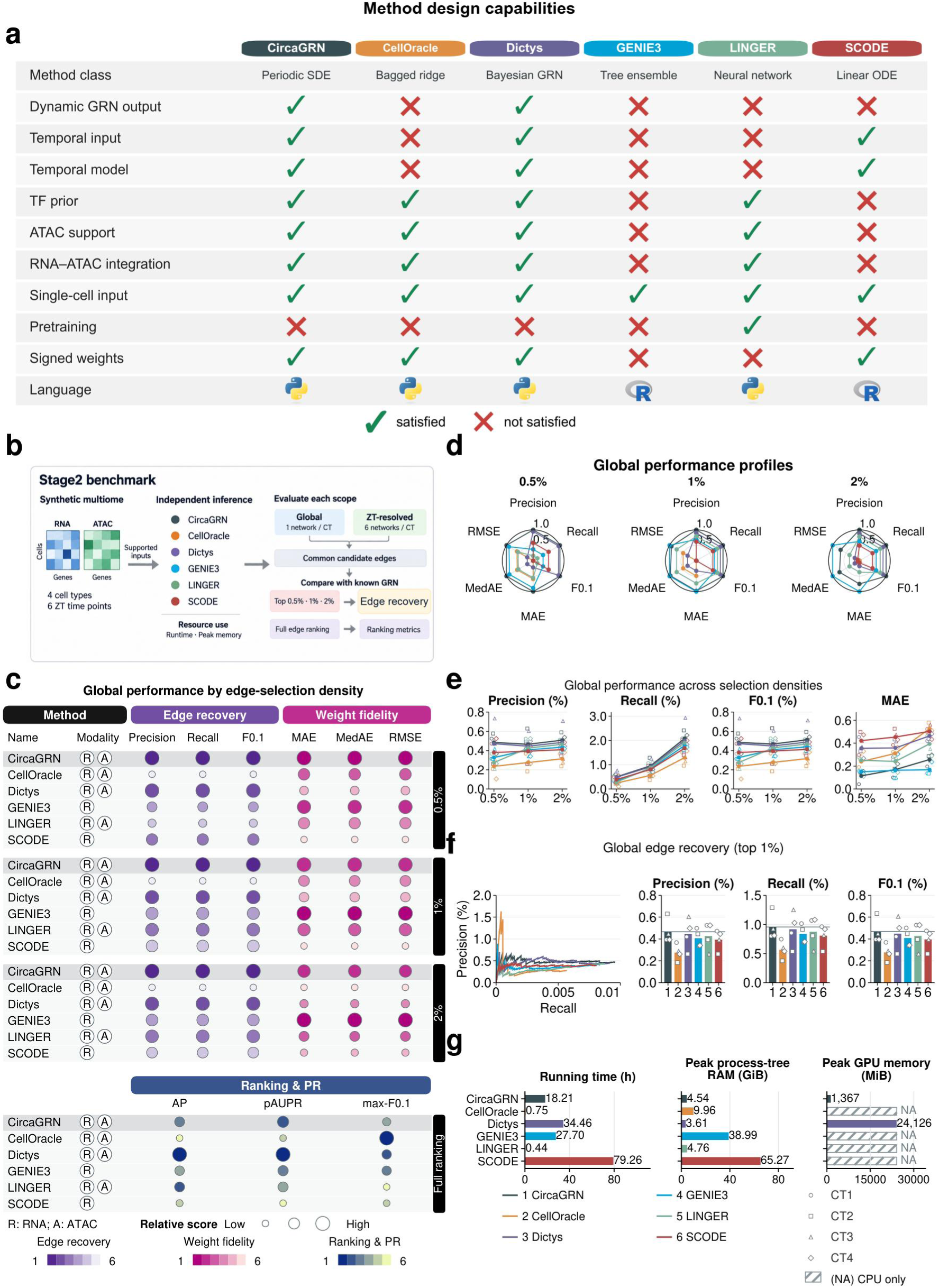
Network inference benchmark on Simulation 1 (harmonic simulation). a) Design capabilities of the CircaGRN module and five comparators. b) Benchmark workflow. c) Global fixed-density recovery and conditional weight errors, alongside metrics over the full ranking. Circle size shows relative metric value and color shows rank (1 is most favorable); R and A denote RNA and ATAC support. d) Normalized Global performance profiles; error axes are reversed so that larger radii are favorable. e) Global precision, recall, F0.1, and conditional weight MAE across selection densities. f) Precision–recall profiles and precision, recall, and F0.1 at the top 1% cutoff. Precision, recall, and F0.1 on the vertical axes are expressed as percentages. Bars and curves show equally weighted means across four CTs, and symbols show individual CTs. Bar positions 1–6 follow the numbered method legend. Dotted lines in the bar panels mark the CircaGRN module mean. g) Running time, peak host RAM, and peak GPU memory increment. Hatched NA bars denote CPU-only workflows. AP, average precision; pAUPR, normalized partial precision–recall area over recall 0–0.3; F0.1, F-score with β = 0.1; MAE, mean absolute error; MedAE, median absolute error; RMSE, root mean square error.

CircaGRN ranked first or second for Global MAE, MedAE, and RMSE at every selection density tested in Simulations 2 and 3. At 0.5%, it achieved the lowest values for all three errors, with mean MAEs of 0.162 and 0.208 in Simulations 2 and 3, respectively. In Simulation 3, it also led all three Global recovery metrics and all three conditional error metrics at 1%. In the ZT-resolved comparisons of both additional simulations, it ranked second for all three conditional errors at 0.5% and 1% (Figures S8a,b and S9a,b).

Across the three simulations, the Global CircaGRN workflow required approximately 18–19 h for four CT fits and approximately 4.0–4.5 GiB of peak host RAM (Figures 3g, S8c and S9c). Compared with Dictys, CircaGRN required approximately 31–34% of the running time and 6–9% of the GPU memory increment in the ZT-resolved comparisons across all three simulations; its host RAM was also lower in Simulations 2 and 3 (Figures S4c, S8d and S9d).

All eight fits in the separate scaling experiment finished within 1 h, with peak host RAM usage below 1 GiB for each fit. With the gene count fixed at 2,000, increasing the cell count from 500 to 10,000 raised running time from 0.074 to 0.890 h, peak host RAM usage from 0.656 to 0.933 GiB, and the GPU memory increment from 332 to 530 MiB. With the cell count fixed at 2,000, increasing the gene count from 500 to 10,000 raised running time from 0.059 to 0.951 h, peak host RAM usage from 0.650 to 0.889 GiB, and the GPU memory increment from 248 to 594 MiB. Across the tested ranges, both memory measures increased less sharply than running time (Figure S4f). Together, these results showed that CircaGRN consistently ranked among the top methods for conditional weight estimation across the three simulations and required less running time and a smaller GPU memory increment than Dictys in the ZT-resolved comparisons.

### 3.5. Cellular phase and continuous regulatory programs in mouse liver

The liver phase atlas included 20,753 nuclei across six sampling ZTs and seven CTs from the published paired mouse liver RNA–ATAC dataset^[8]^. The complete analysis workflow yielded continuous networks for five CTs comprising 20,336 nuclei (Figure 4a). Hep.PV was the largest population (n = 11,545); its circular and petal plots summarized single-nucleus phase estimates and the predicted phase distributions of the six sampling ZT groups. Phase distributions and regulatory programs were also obtained for endothelial cells (n = 2,015), fibroblasts (n = 964), Hep.CV (n = 4,857), and Kupffer cells (n = 955) (Figures S5 and S6). Lymphocytes (n = 289) and cholangiocytes (n = 128) were also retained in the complete phase output for all seven CTs. These displays describe the phases predicted by the ClockVAE module within each annotated population and sampling ZT group.

**Figure 4.**
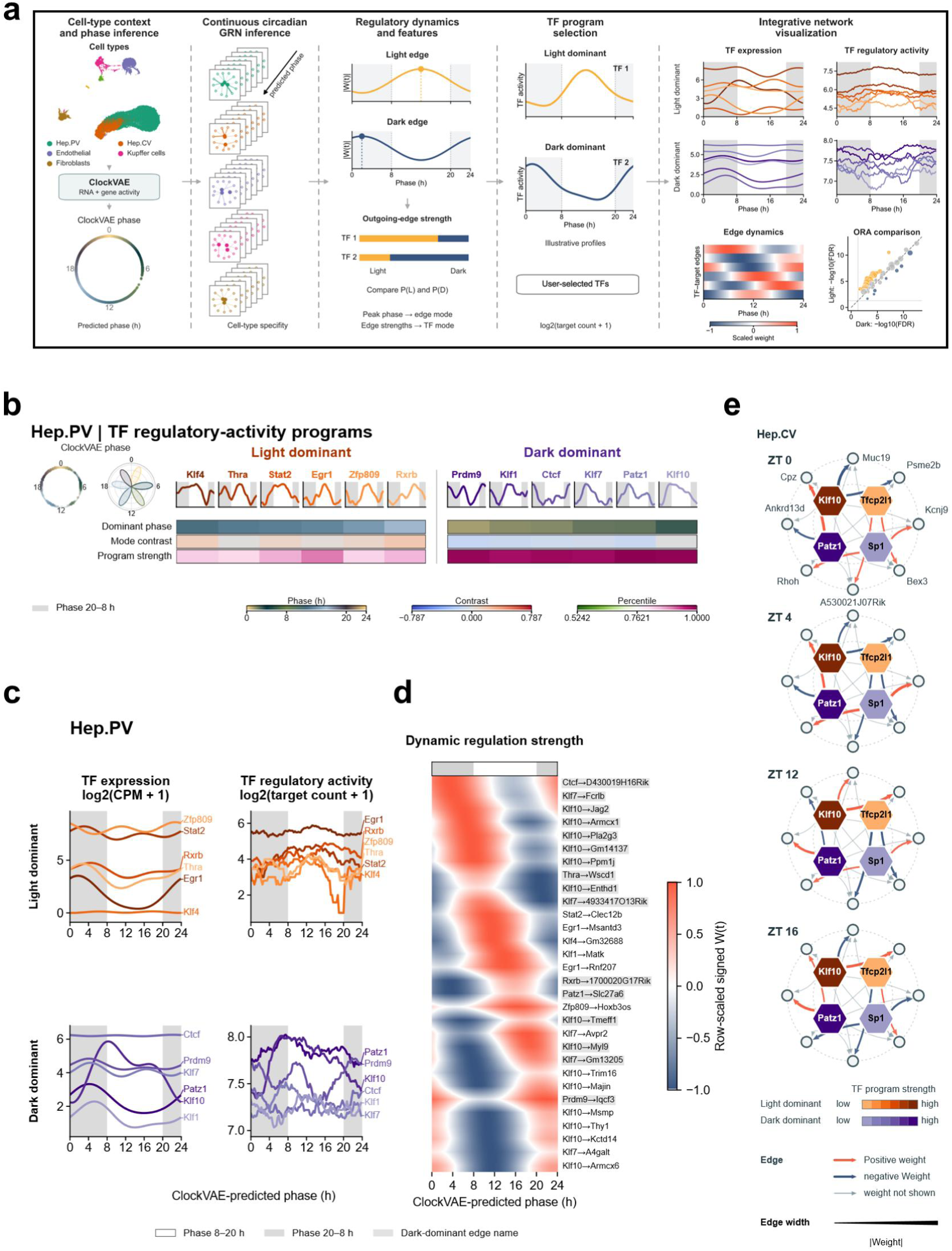
Continuous regulatory dynamics in mouse liver. a) Analysis workflow. b) Hep.PV phase distributions and representative Light- and Dark-dominant TF programs. Points on the unit circle show single-nucleus phases; petals show phase densities for sampling ZT groups. Strips show dominant phase, mode contrast and program strength percentile. c) TF expression and inferred TF regulatory activity. d) Representative signed edge weight functions, scaled row by row to maximum absolute magnitude. Gray phase shading marks 20–8 h; highlighted edge names denote Dark dominance. e) The same Hep.CV subnetwork queried at ZT 0, 4, 12 and 16 on the ZT-anchored inferred phase coordinate. Hexagons denote TFs and circles targets; orange and purple fills denote Light and Dark programs, with darker TF fills indicating greater program strength. Arrows point from TF to target. Red and blue show positive and negative weights, and width increases with absolute weight on a common scale across snapshots. Fixed-width gray arrows show other retained relationships; dashed gray rings guide node placement. Hep.PV, periportal hepatocytes; Hep.CV, pericentral hepatocytes; TF, transcription factor; CPM, counts per million.

Representative Light-dominant TFs in Hep.PV were Egr1, Stat2, Rxrb, Klf4, Zfp809 and Thra, whereas the Dark-dominant representatives were Patz1, Klf10, Prdm9, Ctcf, Klf7 and Klf1. Their inferred TF regulatory activity profiles revealed phase-dependent changes in retained targets (Figure 4b). TF expression and inferred regulatory activity peaked at different phases in Hep.PV. Egr1 expression peaked at approximately 1.75 h and regulatory activity at approximately 13.25 h, whereas Klf10 expression peaked at approximately 8.25 h and activity at approximately 6.50 h (Figure 4c). Expression, inferred activity and outgoing edge profiles were also summarized for six prespecified core clock TFs across the five modeled populations (Figure S7d–h).

The signed weights of representative Hep.PV TF–TG relationships differed across the cycle in the phases at which they increased, decreased, or changed sign. Among the displayed relationships, Klf10→Ppm1j attained its greatest absolute weight at approximately 7.92 h, with a positive fitted weight, whereas Patz1→Slc27a6 attained its greatest absolute weight at approximately 3.62 h, with a negative fitted weight (Figure 4d). Snapshots of a fixed Hep.CV subnetwork showed changes in weight and sign across ZT 0, 4, 12, and 16. Klf10→Muc19 had a negative fitted weight at ZT 0 and a positive weight at ZT 12, whereas Patz1→Cpz changed from a positive to a negative weight over the same interval (Figure 4e). Together, these profiles distinguished TF expression timing from the phase-dependent strength and sign of individual inferred relationships.

### 3.6. Pathway enrichment and independent binding support

Pathway enrichment identified adhesion and signaling themes in the inferred programs. In Hep.PV, homophilic cell–cell adhesion was enriched in both programs (Light: odds ratio 5.79, adjusted q = 1.17 × 10⁻¹⁰; Dark: odds ratio 5.86, q = 2.11 × 10⁻¹¹). Cell–cell adhesion was also enriched among Hep.CV Light-dominant targets (odds ratio 3.23, q = 8.22 × 10⁻¹²), and endothelial Dark-dominant targets were enriched for GPCR ligand binding (odds ratio 7.28, q = 5.96 × 10⁻²⁸) (Figure S7a–c).

An independent comparison with published mouse liver KLF10 ChIP-seq promoter annotations at ZT9 supported nine distinct inferred Klf10 target relationships across the Hep.CV and Hep.PV networks^[25]^. Cacnb3, Hkdc1, Lpcat4, and Slc9a5 were retained in both hepatocyte populations. Additional supported targets were Cacna1g and Ddah2 in Hep.CV, and Cftr, Cybrd1, and Oas3 in Hep.PV. These targets connected the inferred programs to processes annotated in the published reference, including ion transport (Cacna1g, Cacnb3, Cftr, and Slc9a5), carbohydrate metabolism (Hkdc1), lipid metabolism (Lpcat4), and amino acid and small-molecule metabolism (Ddah2). Together, functional annotations and independent binding evidence supported the biological interpretation of these inferred relationships.

## 4. Discussion

ChronoRegNet links cellular circadian phase to continuous periodic regulatory functions. ClockVAE integrates paired molecular profiles around a common temporal reference, while CircaGRN relates the inferred phase coordinate to periodic TF–TG weights. The same fitted relationship can be queried throughout the cycle, allowing its timing and strength to be compared on a common basis. Building on approaches that organize single-cell temporal states^[4, 6]^, this connection supports interpretation of how candidate regulatory relationships vary across the day. Circular pooling connects the two modules by combining cellular phase point estimates with concentration information from the fused molecular representation. The resulting summaries inform the harmonic predictors used by CircaGRN.

Evaluation of the ClockVAE module connects three aspects of phase refinement: the information gained from molecular profiles beyond sampling ZT, the contribution of RNA–ATAC fusion, and accuracy relative to established phase estimation methods. At the evaluated κbio values above 0.2, ClockVAE with selected rhythmic genes achieved lower errors than direct sampling ZT assignment, indicating that molecular profiles provided phase information beyond the shared sampling label. Its largest improvement over the trained model using background molecular features occurred at κbio = 1.6 (Figure 2g,h). At κbio = 2.0, both trained models improved on direct assignment. These findings indicate that molecular profiles contribute information about cellular phase beyond a shared sampling label, with selected rhythmic genes providing an additional informative component.

The modality comparison further supports using complementary molecular views of the same cell. MultiVI established joint latent modeling of expression and accessibility^[9]^, while multimodal variational autoencoders and scTFBridge provide precedents for product of experts inference^[12, 18]^. ClockVAE applies this principle to circular representations, with modality-specific latent concentrations informing the contribution of ATAC-derived evidence. The circular geometry preserves the adjacency of phases across the cycle boundary. In the matched ablation, the mean validation MAE decreased from 1.134 h with RNA alone to 1.004 h with fixed equal RNA–ATAC fusion and 0.844 h with gated PoE. The improvement with both modalities supports the contribution of chromatin information, while the further decrease with PoE supports its circular fusion strategy within this comparison.

Against Tempo, Cyclum, and CYCLOPS, the complete ClockVAE module achieved the highest phase estimation accuracy in the principal benchmark. In the principal 10,000-cell cohort, ClockVAE achieved a circular MAE of 0.86 h, compared with 3.19–5.98 h for Tempo, Cyclum, and CYCLOPS, together with a circular correlation of 0.96 and 94.3% accuracy within 2 h (Figure 2c–f). Its MAE remained between 0.834 and 0.889 h across the four CTs, indicating that the favorable aggregate result was shared across the modeled populations. The cell-count comparison further showed substantially lower errors in the larger cohorts than in the smallest cohort (Figure S3f). Taken together, the sampling ZT comparison, modality ablation, and principal benchmark support ClockVAE as the most accurate phase estimator among the methods evaluated in that principal comparison and support the use of joint molecular information for ZT-anchored phase refinement.

The value of the CircaGRN module for circadian network analysis depends jointly on inference performance, continuous temporal representation, and computational cost. In Simulation 1, CircaGRN led Global precision, recall, and F0.1 at all three selection densities, while maintaining low conditional errors for recovered weights. Simulations 2 and 3 extended the comparison to dispersed peak timings and periodic spline regulation. Across all three simulations and Global selection densities, CircaGRN ranked first or second for each conditional weight error, and in Simulation 3 its recovery and weight estimation advantages coincided at 1%. Assessing recovery, complete rankings, and conditional errors together follows the evaluation principles of BEELINE and BEAR-GRN^[27–28]^. These findings support a recurring strength in estimating the relative magnitude of recovered regulatory relationships across different generating patterns, alongside leading recovery ranks among the compared methods in several settings.

The value of these weight estimates for circadian analysis also depends on how each fitted network represents time. GENIE3, which achieved lower conditional weight errors in selected Global settings (Figure 3c, S8a, and S9a), ranks candidate regulators using their importance in regression tree ensembles that predict target expression. This representation captures regulatory associations, but separate fits to sampling groups produce separate networks rather than a single weight function that can be queried between sampling times. CircaGRN instead represents each relationship by a continuous periodic function, providing its strength, sign, and peak timing throughout the cycle (Figure 3a). Existing approaches connect cyclic signal enhancement with network inference or model changing networks along cellular trajectories^[14–16]^. Among the six methods compared here, Dictys also supports continuous dynamic network modeling and achieved lower conditional weight errors in selected ZT-resolved settings (Figure S8b and S9b). However, continuous trajectory modeling does not by itself impose a recurring 24 h cycle. CircaGRN incorporates this recurrence directly into each TF–TG weight function, so that its values join continuously at 0 and 24 h. This periodic construction allows baseline strength and rhythmic changes to be followed for the same relationship across the cycle boundary.

Among methods capable of continuous dynamic modeling, computational cost provides a further basis for comparison. In the recorded ZT-resolved benchmarks across the three simulations, CircaGRN required approximately 31–34% of the running time and 6–9% of the GPU memory increment of Dictys; peak host RAM was also lower in Simulations 2 and 3 (Figure S4c, S8d, and S9d). Thus, the continuous queries offered by CircaGRN were obtained with substantially lower time and GPU memory requirements in these comparisons. The separate scaling experiment also showed that increasing cell or gene counts remained computationally tractable over the tested range, with modest memory growth accompanying longer fitting times (Figure S4f).

Together, these three levels of evidence support the practical advantage of CircaGRN for continuous circadian network analysis. Its recovery and conditional weight results provide the empirical basis; its periodic representation makes the timing, strength, and sign of those relationships accessible throughout the cycle; and its measured resource requirements make that continuous analysis more economical than the Dictys workflows evaluated here. This combination favors CircaGRN when reliable weight estimation, continuous temporal interpretation, and computational feasibility are considered jointly.

The liver application shows why separating Light- and Dark-dominant regulatory programs is biologically informative. The published atlas mapped circadian variation in liver transcription and chromatin accessibility^[8]^. Grouping inferred relationships by the phase of their strongest absolute weights identifies when the inferred regulatory weights are strongest. In Hep.PV, adhesion-related targets were enriched in both programs, connecting a shared cellular function to distinct temporal groups of relationships. In Hep.CV and endothelial cells, the displayed programs additionally connected phase-dependent regulation to cell–cell adhesion and ligand-mediated signaling, respectively. Offsets between TF expression and inferred regulatory activity further separate transcript timing from the timing of represented target relationships. Temporal coordination of TF occupancy, chromatin state, and transcription provides biological context for this distinction^[1–2]^. Published liver KLF10 ChIP-seq data supplied independent binding support for nine inferred target relationships across the hepatocyte networks^[25]^. Together, the program assignments and continuous weight functions organize shared or distinct biological processes by regulatory timing and identify specific relationships and phases for further investigation.

Several limitations should be addressed in future work. First, the accuracy of recovered weights and the ability to rank the complete candidate network reflect different inference challenges. In Simulation 2, favorable conditional weight estimates coexisted with limited separation of true relationships in the full ranking (Figure S8a,b); dispersed peak timings, noisy population snapshots, phase estimation error, and overlapping regulator signals may contribute to this difference. Second, the current first harmonic representation assumes a fixed 24 h cycle. Richer periodic bases and period estimation could accommodate more complex rhythms, while improved phase estimates and more even phase coverage could further support estimation of regulatory functions. Third, candidate coverage depends on chromatin and TF priors, motivating extensions that incorporate accessibility changes across phase. Independent circadian RNA–ATAC cohorts and targeted TF perturbations would further assess transfer across biological settings and test prioritized relationships.

## 5. Conclusion

ChronoRegNet links cellular circadian phase to continuous periodic regulatory functions. Paired RNA and chromatin profiles inform cellular phase, and the fitted edge functions describe how candidate TF–TG relationships vary throughout the daily cycle. Supported by the simulation comparisons and liver application, this framework helps identify when relationships are strongest and select relationships and phases for biological investigation.

## Acknowledgements

This work was supported by the Key Technology Research and Industrialization Demonstration Project of Qingdao (Grant No. 26-1-1-gjgg-66-nsh).

## Author Contributions

Lishan Xiao contributed to conceptualization, study design, methodology, software development, formal analysis, visualization, and preparation of the original draft. Hanmo Zhang and Congcong Wang contributed to data curation, formal analysis, visualization, methodology, and validation. Kun Gong, Junfang Li, Liang Zhao, and Tingyu Zong contributed to data curation, investigation, and validation. Zhibin Wang contributed to supervision and validation. Kenneth A. Dyar contributed to the review and supervision of the study. Celia Pilar Martinez-Jimenez and Liwei Zhang contributed to conceptualization, study design, supervision, and manuscript review. Pin Sun contributed to project administration and supervision.

## Data and Code Availability

The public mouse liver RNA–ATAC dataset is available from the Gene Expression Omnibus under accession GSE288579. The ChronoRegNet source code, analysis scripts, numerical source tables, and environment specifications are available at https://github.com/Liwei-DynamicsLab/ChronoRegNet.

## Supporting Information

**Figure S1.**
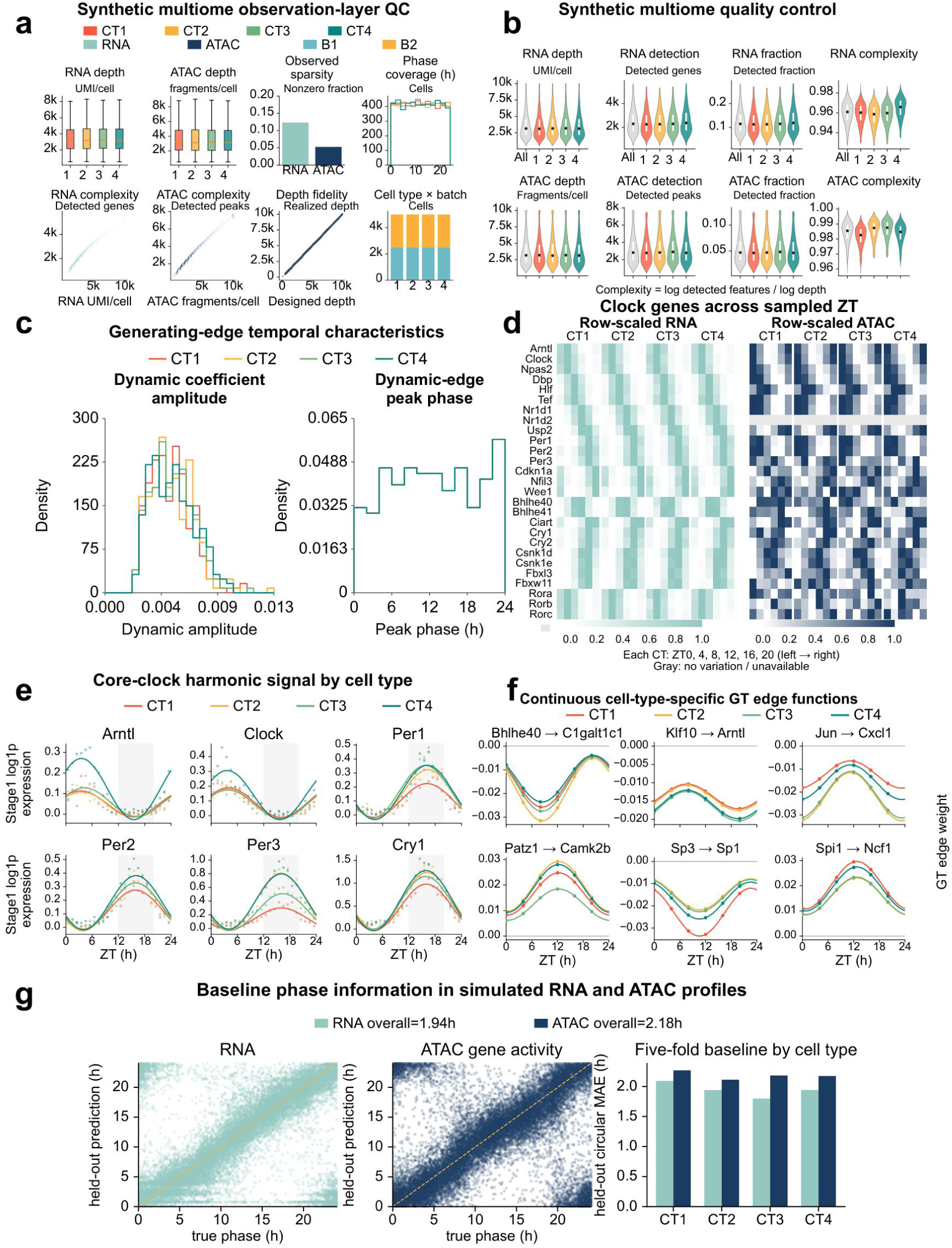
Synthetic multiome quality control and generating signals (20,000 cells; four CTs). a) Observation depth, sparsity, phase coverage and batch balance. Boxplots show medians, IQRs and 1.5-IQR whiskers. b) Feature-detection and complexity distributions; points show medians and white segments the IQR. c) Cell-type-specific density distributions of generating-edge dynamic amplitudes and peak phases. d) Row-scaled RNA and ATAC clock-gene profiles across sampling ZTs. e) Representative RNA phase profiles; gray shading marks 12–20 h. f) Continuous generating-edge weights with the six exported ZT snapshots marked. g) Baseline phase information in simulated RNA and ATAC profiles, shown by out-of-fold predictions and CT-level circular MAE from the fixed five-fold ridge model. CT, cell type; GT, generating ground truth; IQR, interquartile range; ZT, zeitgeber time.

**Figure S2.**
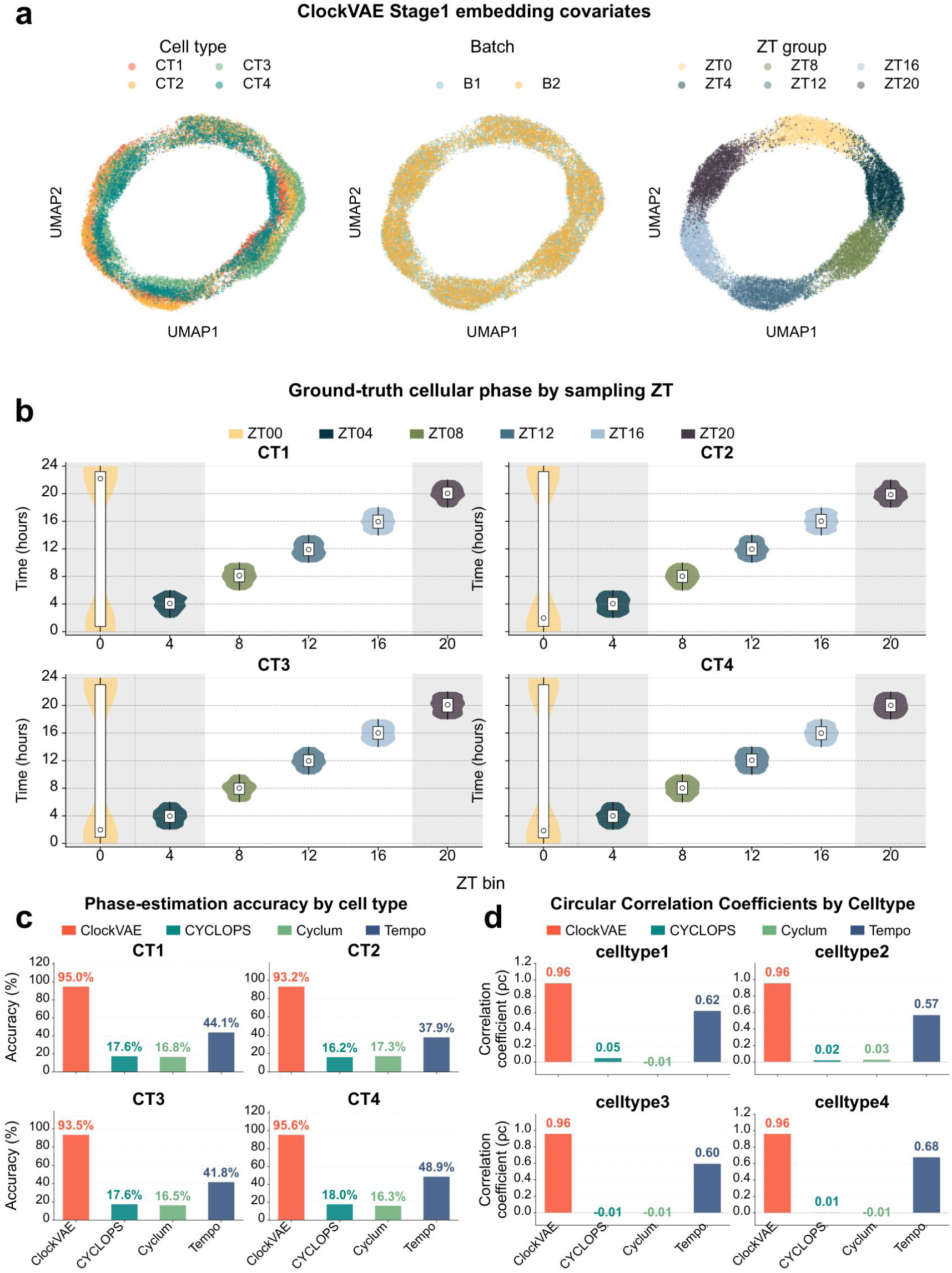
Embedding covariates and CT-stratified phase recovery. a) The ClockVAE module encoder UMAP colored by CT, batch and sampling ZT (20,000 cells). b) Ground-truth cellular phase distributions by sampling ZT. Violin widths show density; points, medians; boxes, IQRs; whiskers, 1.5-IQR bounds. Gray shading marks ZT20–ZT8. c) Phase-estimation accuracy within 2 h by cell type. d) Circular association between predicted and generating phase. Panels b–d summarize all 10,000 comparison cells, with 2,500 cells per CT.

**Figure S3.**
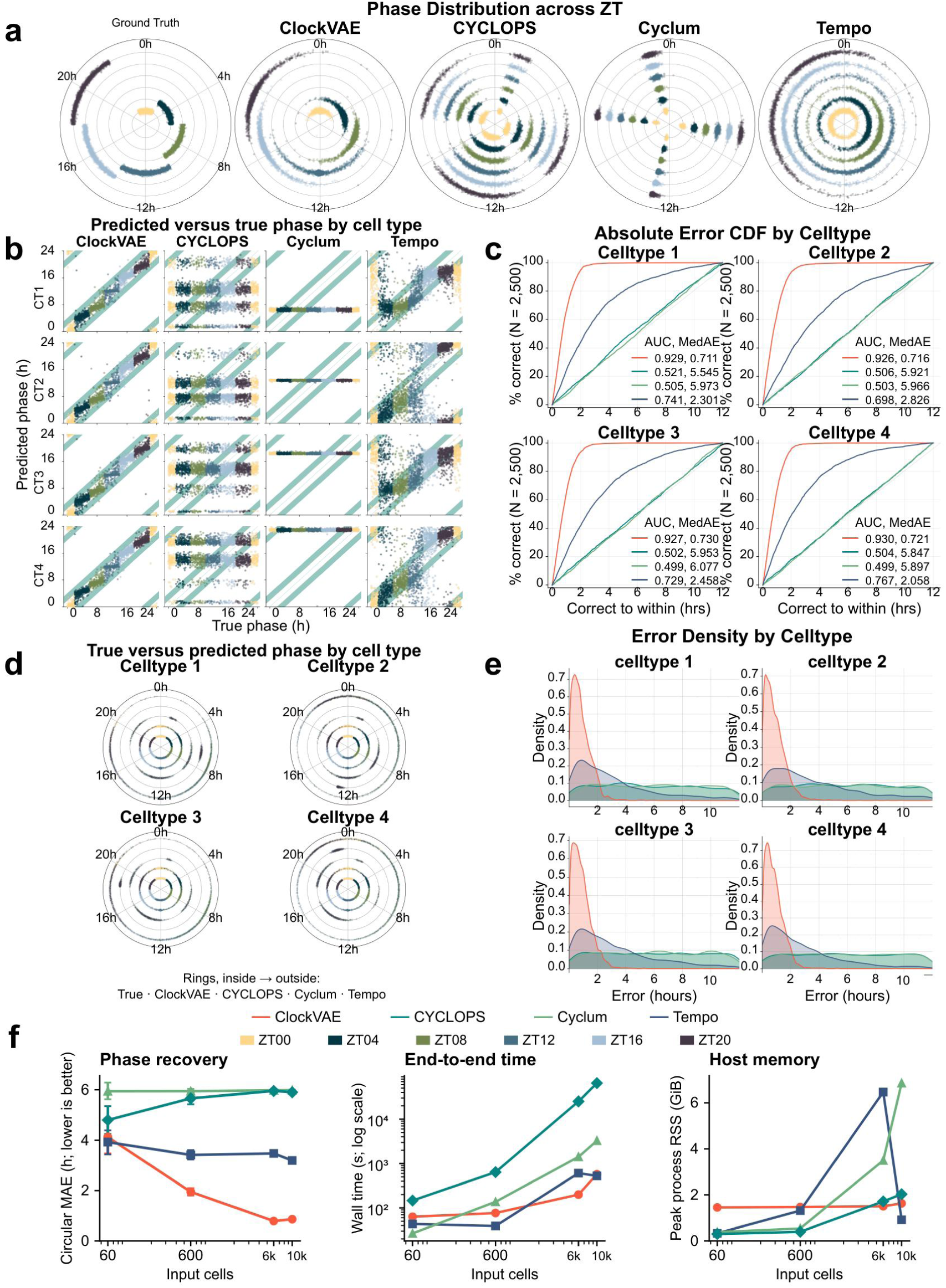
CT-stratified phase recovery and input-size sensitivity. a) Generating and predicted phase distributions; rings distinguish sampling ZTs. b) Predicted versus generating phase by method and CT, with all 2,500 cells per CT shown. Bands mark circular errors within 2 h and between 2 and 4 h. c) Cumulative circular-error curves, AUC and MedAE. d) Circular phase displays; rings distinguish GT and the four methods. e) Circular-error densities. Panels a–e include all 10,000 comparison cells. f) From left to right, circular MAE, fitting and inference time, and peak host memory across input sizes. MAE error bars show 95% percentile intervals from 1,000 cell bootstrap samples stratified by CT and sampling ZT conditional on fitted predictions and calibration. AUC, normalized area under the 0–12 h cumulative-error curve; MedAE, median absolute error.

**Figure S4.**
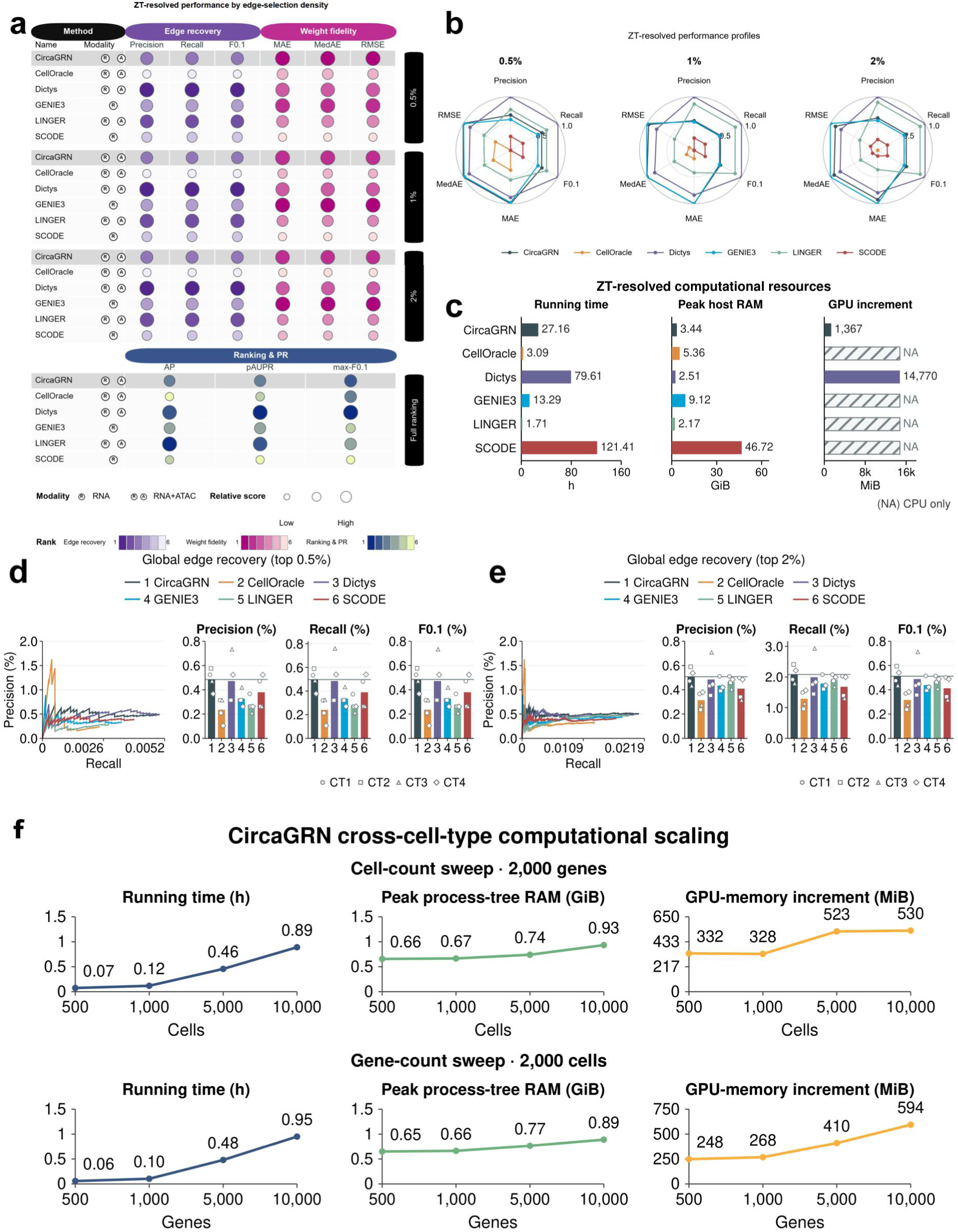
Phase-resolved network performance and computational scaling in Simulation 1. a) Recovery and conditional weight errors at selection densities of 0.5%, 1%, and 2%, alongside full-ranking metrics; circle size shows relative metric value and color rank. b) Normalized performance profiles; larger radii are favorable. c) ZT-resolved running time, recorded process-tree RAM and baseline-referenced GPU-memory increment. The CircaGRN GPU value is the recorded CT1 increment, and GENIE3 RAM is the representative CT3/ZT12 record. d,e) Global precision–recall profiles and precision, recall, and F0.1 at the top 0.5% and 2% selections. Precision, recall, and F0.1 on the vertical axes are expressed as percentages. Bars and curves show equally weighted means across four CTs, symbols show individual CTs, and dotted lines in the bars mark the CircaGRN module mean. Bar positions 1–6 follow the numbered method legend. f) Recorded time, host RAM and GPU-memory increments for cell-count and gene-count sweeps. Each scale represents one deterministic task. Time is in hours, host memory in GiB and GPU-memory increment in MiB. Hatched NA bars in panel c denote CPU-only workflows. Metric definitions follow Figure 3 and Section 2.4.3; resource definitions are given in Section 2.4.3 (Computational resources).

**Figure S5.**
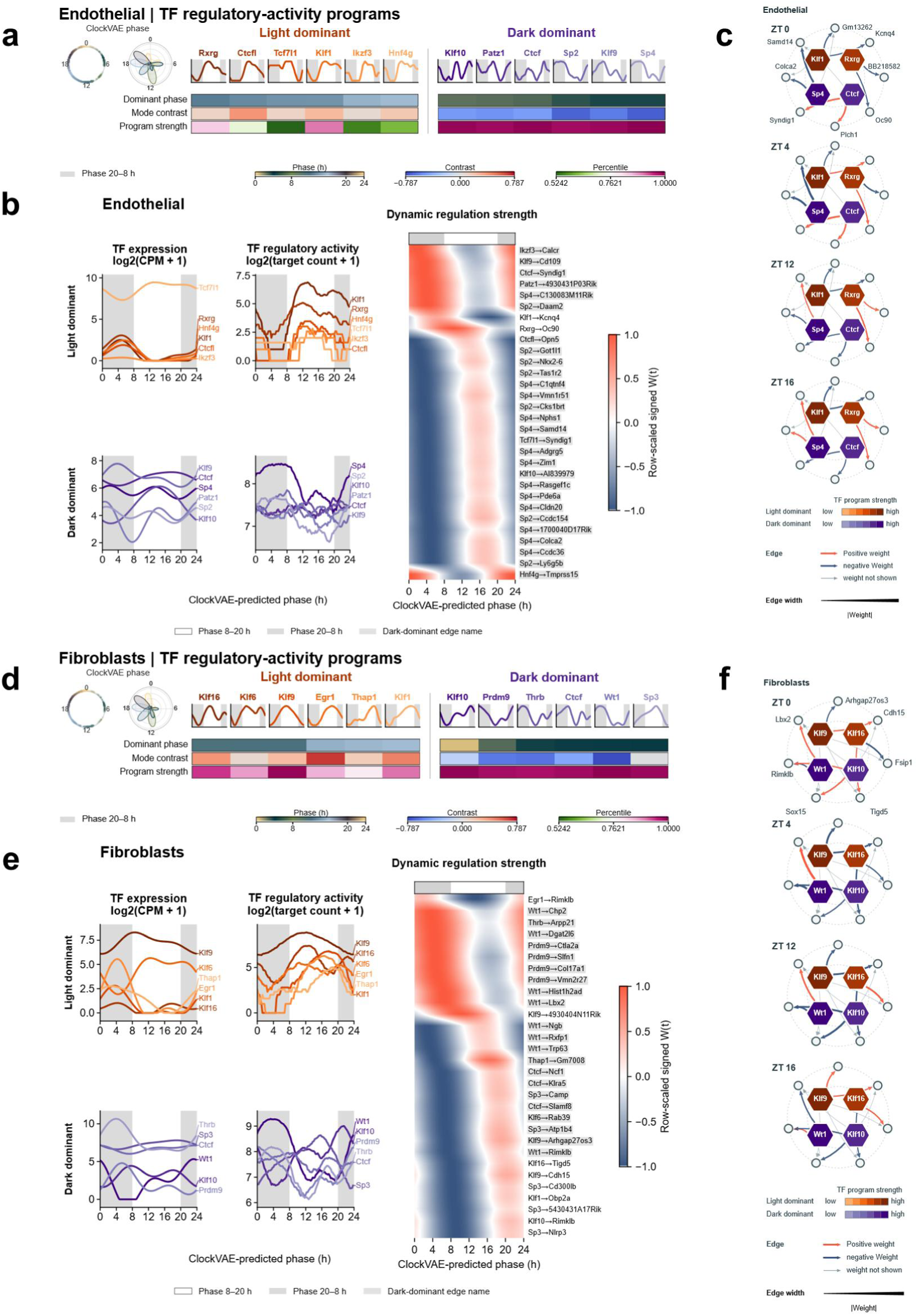
Regulatory programs in endothelial cells (a–c; 2,015 nuclei) and fibroblasts (d–f; 964 nuclei). a,d) Predicted phase distributions and representative TF programs. b,e) TF expression, inferred TF regulatory activity and row-scaled signed edge weights. c,f) The same subnetworks queried at ZT 0, 4, 12 and 16 on the ZT-anchored inferred phase coordinate. Orange and purple hexagons denote Light- and Dark-dominant TFs; darker fills indicate greater program strength. Circles denote targets. Arrow direction, weight sign and width, gray retained edges, and dashed guide rings follow Figure 4e. Gray phase shading marks 20–8 h; highlighted edge names denote Dark dominance. Expression is log₂(CPM + 1), regulatory activity log₂(target count + 1), and heatmap rows are scaled to maximum absolute weight.

**Figure S6.**
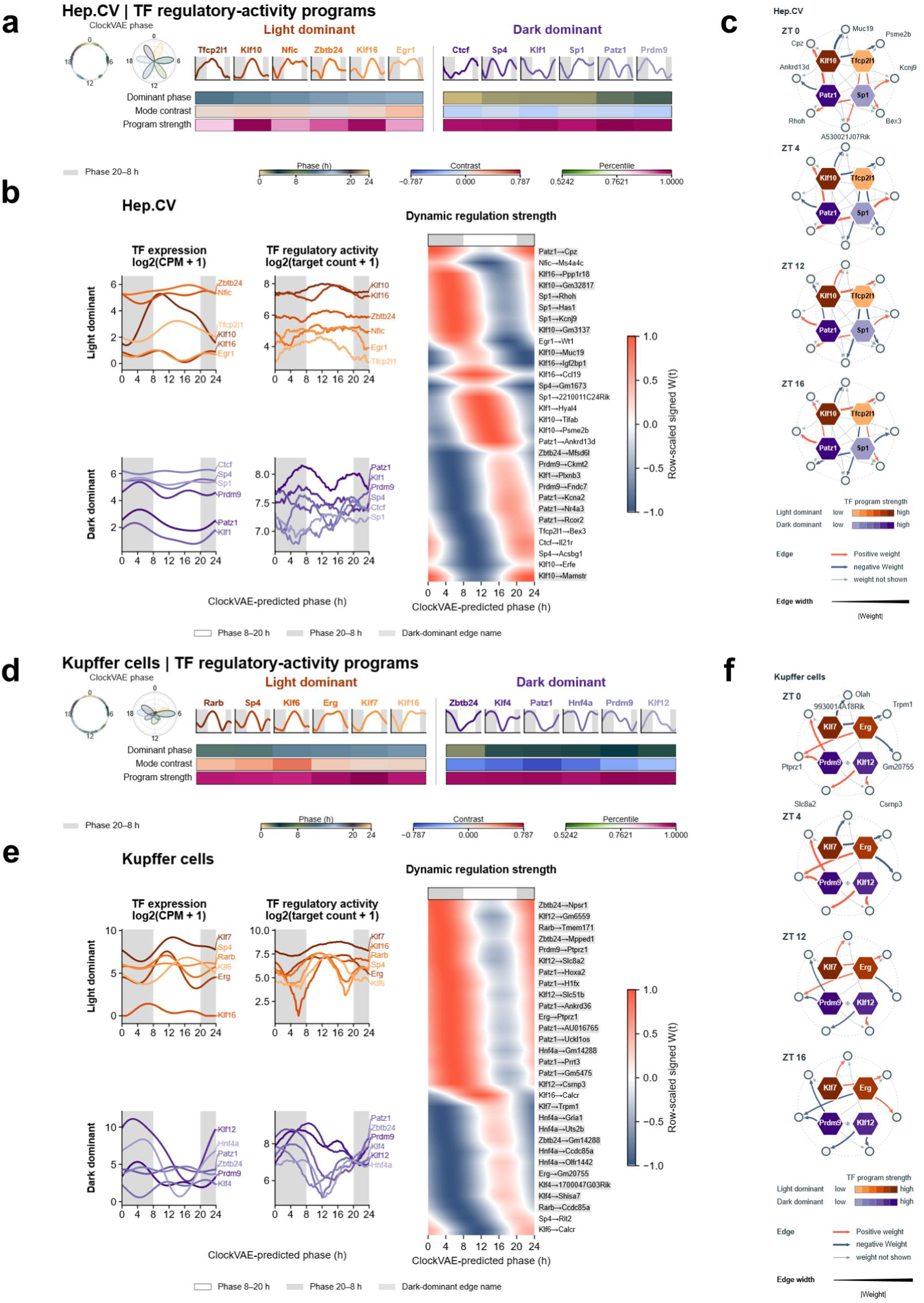
Regulatory programs in Hep.CV (a–c; 4,857 nuclei) and Kupffer cells (d–f; 955 nuclei). a,d) Predicted phase distributions and representative TF programs. b,e) TF expression, inferred TF regulatory activity and row-scaled signed edge weights. c,f) The same subnetworks queried at ZT 0, 4, 12 and 16 on the ZT-anchored inferred phase coordinate. All phase, program, node and edge encodings follow Figure 4 and S5; gray phase shading marks 20–8 h and highlighted edge names denote Dark dominance.

**Figure S7.**
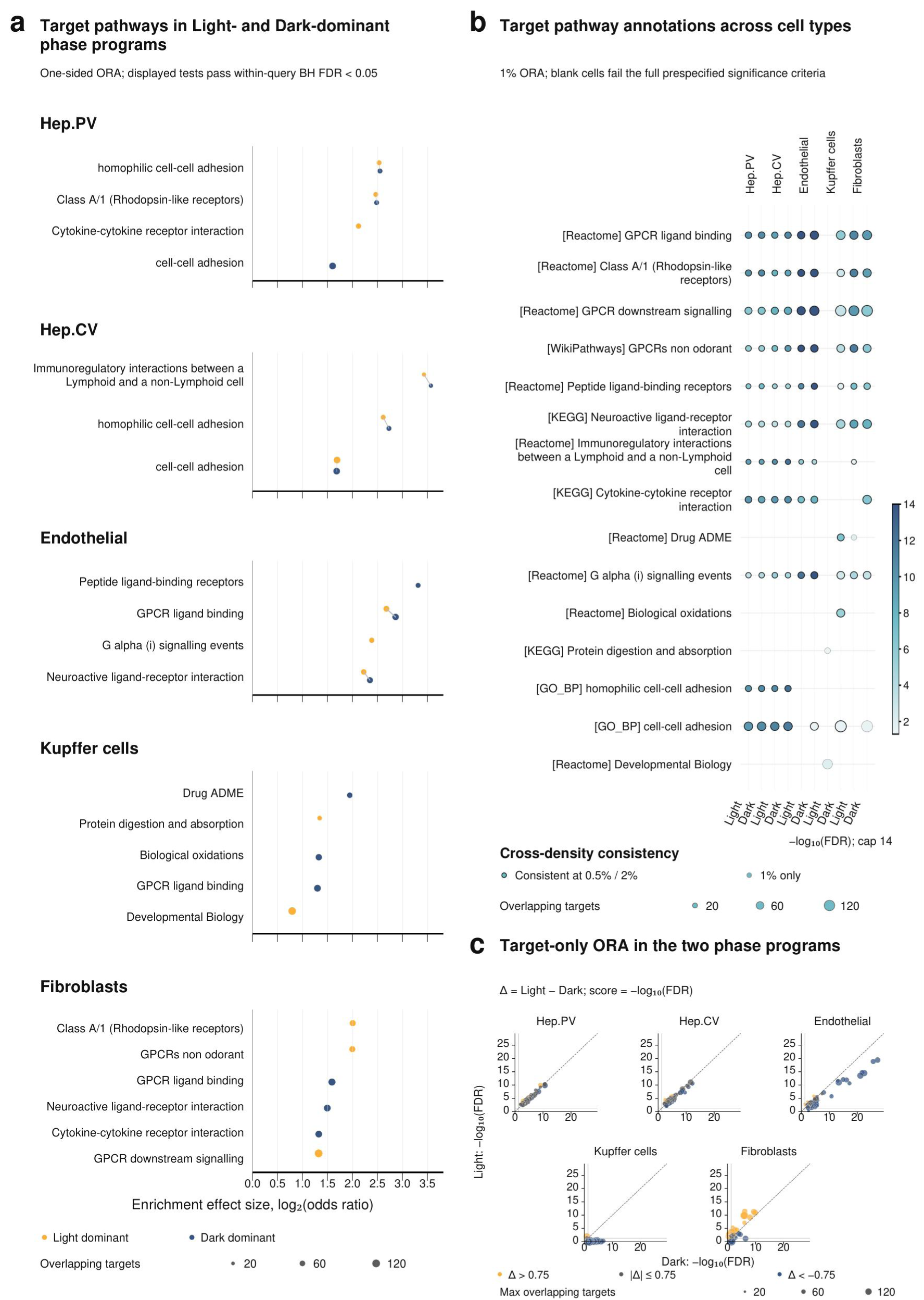
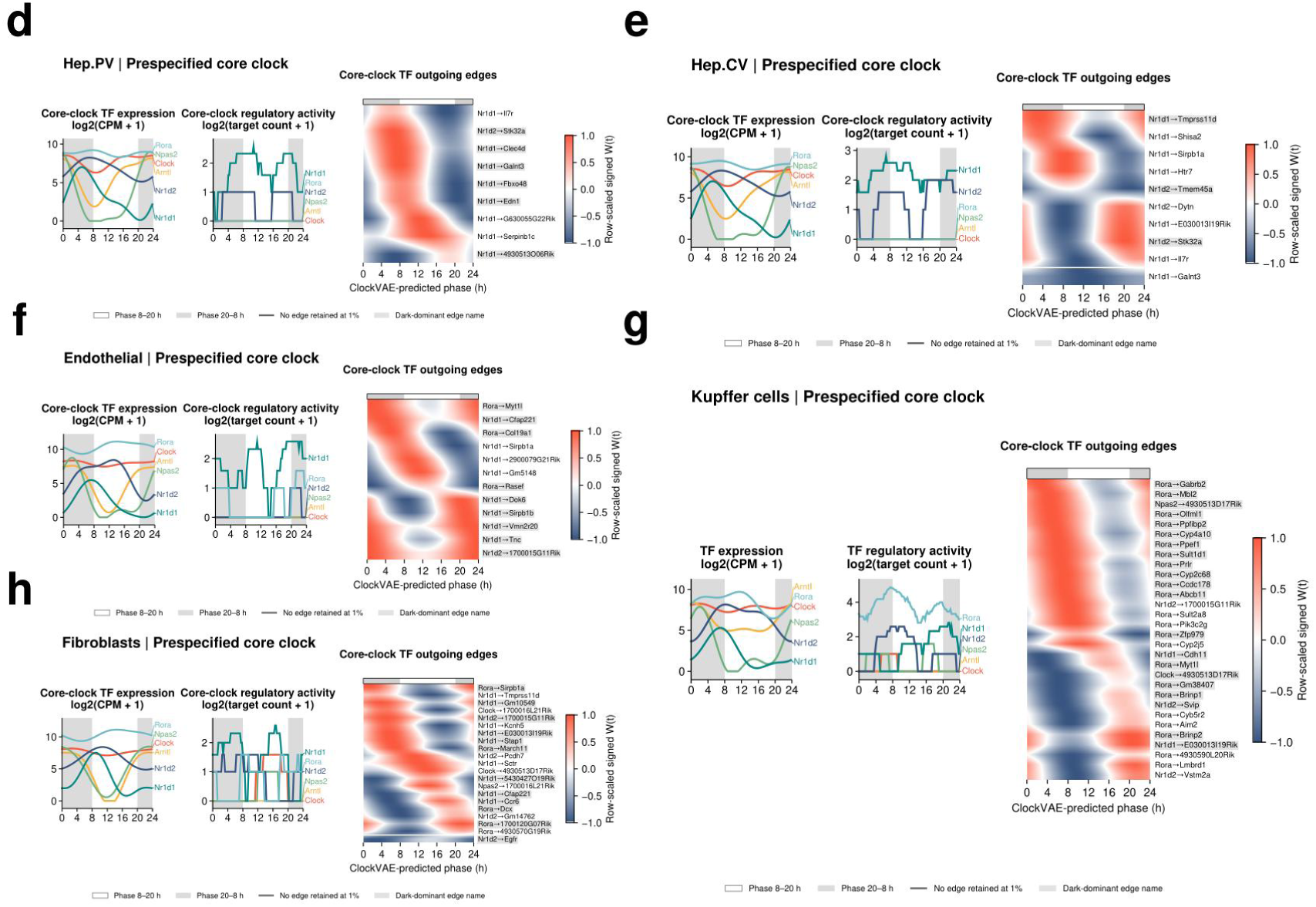
Pathway enrichment and core-clock TF profiles. a) Selected Light- and Dark-program enrichments: position shows log₂(odds ratio), size target overlap, and connecting lines the same term in both programs. b) Enrichment atlas for the 1% target sets: color shows −log₁₀(adjusted P), size target overlap, and outlines indicate terms also significant at 0.5% or 2% selection density. c) Dark-program enrichment scores on the horizontal axis and Light-program scores on the vertical axis, both expressed as −log₁₀(adjusted P). The diagonal marks equal scores; orange and blue indicate Light and Dark scores exceeding the other by more than 0.75, respectively. Gray denotes absolute differences of at most 0.75, and point size shows the larger target overlap. Enrichment uses one-sided hypergeometric tests with Benjamini–Hochberg adjustment; displayed terms meet q < 0.05, odds ratio > 1, and at least three overlapping targets. d–h) Expression, inferred TF regulatory activity, and signed outgoing-edge profiles for six prespecified clock TFs in Hep.PV, Hep.CV, endothelial cells, Kupffer cells, and fibroblasts. Dashed activity curves mark zero selected targets; other scales and shading follow Figure 4.

**Figure S8.**
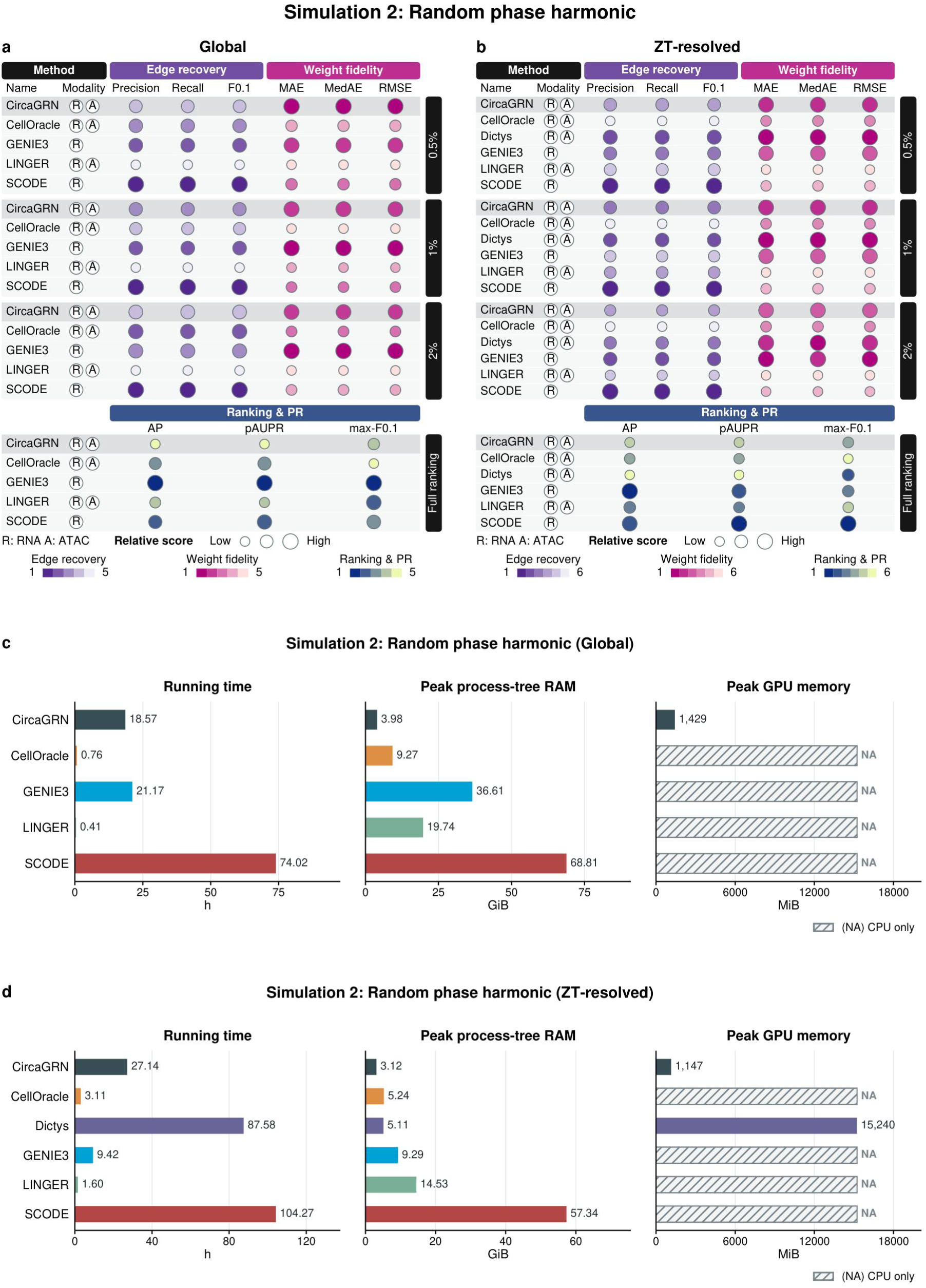
Network inference in Simulation 2 (random phase harmonic simulation). a) Global comparison. The matrix summarizes equally weighted CT-level results at 0.5%, 1%, and 2% selection densities and over the full ranking. Circle area scales with the relative score for each metric and density, with larger circles indicating better performance. Color denotes rank, with rank 1 most favorable. Weight errors are conditional on correctly recovered relationships. Global ranks are based on the five methods with available results. R and A denote RNA and ATAC support. Metric definitions follow Figure 3 and Section 2.4.3. b) ZT-resolved comparison of all six methods. The six sampling ZTs are evaluated separately, summarized within each CT, and then averaged across four CTs. Selection densities, circle area, rank colors, and metric definitions follow panel a and Section 2.4.3. c,d) Computational resources for the Global and ZT-resolved analyses, respectively. Running time is reported in hours, recorded peak process-tree RAM in GiB and GPU-memory increment above the prelaunch baseline in MiB. The GPU increments were obtained in separate measurements using the same baseline definition. Hatched NA bars denote CPU-only workflows. The CircaGRN Global record covers the complete four-CT fitting workflow, and each evaluation scope is summarized separately. Resource definitions follow Section 2.4.3 (Computational resources).

**Figure S9.**
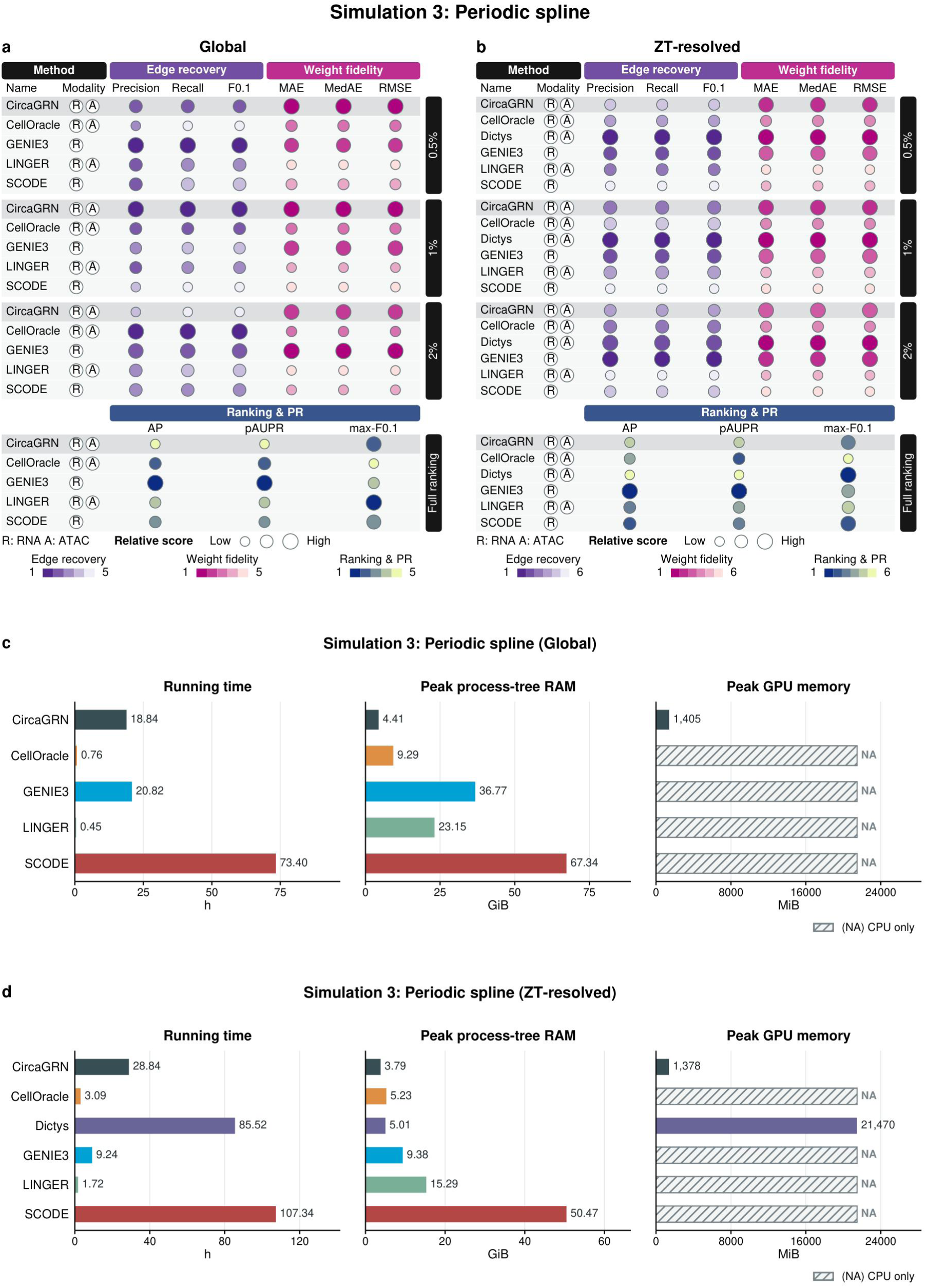
Network inference and computational resources in Simulation 3 (periodic spline simulation). a) Global comparison of the five methods with available results. b) ZT-resolved comparison of all six methods. Fixed-density results use 0.5%, 1% and 2% selections, followed by full-ranking AP, normalized partial precision–recall area and max-F0.1. Circle area represents the relative metric score, with larger circles indicating more favorable values; color denotes rank within each displayed scope and metric, with rank 1 most favorable. Weight errors are conditional on correctly recovered relationships. For the ZT-resolved comparison, the six sampling ZTs are summarized within each CT before equal weighting across four CTs. R and A denote RNA and ATAC. c,d) Global and ZT-resolved computational resources, respectively. Time is in hours, recorded peak process-tree RAM in GiB and baseline-referenced GPU-memory increment in MiB. GPU increments were obtained in separate measurements using the same baseline definition; hatched NA bars denote CPU-only workflows. The CircaGRN Global resource record covers a single four-CT fitting workflow. Metric and resource definitions follow Section 2.4.3.

## References

[1] N. Koike, S.-H. Yoo, H.-C. Huang, et al., Transcriptional Architecture and Chromatin Landscape of the Core Circadian Clock in Mammals, Science 2012, 338 (6105), 349–354, 10.1126/science.1226339.

[2] J. Yeung, J. Mermet, C. Jouffe, et al., Transcription factor activity rhythms and tissue-specific chromatin interactions explain circadian gene expression across organs, Genome Research 2018, 28 (2), 182–191, 10.1101/gr.222430.117.

[3] D. K. Welsh, S.-H. Yoo, A. C. Liu, J. S. Takahashi, S. A. Kay, Bioluminescence Imaging of Individual Fibroblasts Reveals Persistent, Independently Phased Circadian Rhythms of Clock Gene Expression, Current Biology 2004, 14 (24), 2289–2295, 10.1016/j.cub.2004.11.057.

[4] B. J. Auerbach, G. A. FitzGerald, M. Li, Tempo: an unsupervised Bayesian algorithm for circadian phase inference in single-cell transcriptomics, Nature Communications 2022, 13 (1), 6580, 10.1038/s41467-022-34185-w.

[5] R. C. Anafi, L. J. Francey, J. B. Hogenesch, J. Kim, CYCLOPS reveals human transcriptional rhythms in health and disease, Proceedings of the National Academy of Sciences 2017, 114 (20), 5312–5317, 10.1073/pnas.1619320114.

[6] S. Liang, F. Wang, J. Han, K. Chen, Latent periodic process inference from single-cell RNA-seq data, Nature Communications 2020, 11 (1), 1441, 10.1038/s41467-020-15295-9.

[7] A. Nikhat, T. Mandal, N. Veerasubramanian, S. Chakrabarti, Transcriptional noise sets fundamental limits to decoding circadian clock phase from single-cell RNA snapshots, iScience 2026, 29 (4), 115394, 10.1016/j.isci.2026.115394.

[8] C. Y. Tong, C. Li, A. Jacq, et al., Single-cell Multiomic and Spatiotemporal Dissection of the Liver Circadian Clock, Genomics, Proteomics & Bioinformatics 2026, qzag050, 10.1093/gpbjnl/qzag050.

[9] T. Ashuach, M. I. Gabitto, R. V. Koodli, G.-A. Saldi, M. I. Jordan, N. Yosef, MultiVI: deep generative model for the integration of multimodal data, Nature Methods 2023, 20 (8), 1222–1231, 10.1038/s41592-023-01909-9.

[10] C. Bravo González-Blas, S. De Winter, G. Hulselmans, et al., SCENIC+: single-cell multiomic inference of enhancers and gene regulatory networks, Nature Methods 2023, 20 (9), 1355–1367, 10.1038/s41592-023-01938-4.

[11] Q. Yuan, Z. Duren, Inferring gene regulatory networks from single-cell multiome data using atlas-scale external data, Nature Biotechnology 2025, 43 (2), 247–257, 10.1038/s41587-024-02182-7.

[12] F.-a. Wang, C. Yi, J. Chen, R. He, J. Liu, Y. Li, scTFBridge: a disentangled deep generative model informed by TF-motif binding for gene regulation inference in single-cell multi-omics, Nature Communications 2025, 16 (1), 9166, 10.1038/s41467-025-64227-y.

[13] Y. Lin, T.-Y. Wu, X. Chen, et al., Data integration and inference of gene regulation using single-cell temporal multimodal data with scTIE, Genome Research 2024, 34 (1), 119–133, 10.1101/gr.277960.123.

[14] L. Wang, N. Trasanidis, T. Wu, et al., Dictys: dynamic gene regulatory network dissects developmental continuum with single-cell multiomics, Nature Methods 2023, 20 (9), 1368–1378, 10.1038/s41592-023-01971-3.

[15] W. Zhao, E. Larschan, B. Sandstede, R. Singh, Optimal transport reveals dynamic gene regulatory networks via gene velocity estimation, PLOS Computational Biology 2025, 21 (5), e1012476, 10.1371/journal.pcbi.1012476.

[16] J. Karin, Y. Bornfeld, M. Nitzan, scPrisma infers, filters and enhances topological signals in single-cell data using spectral template matching, Nature Biotechnology 2023, 41 (11), 1645–1654, 10.1038/s41587-023-01663-5.

[17] D. P. Kingma, M. Welling, Auto-Encoding Variational Bayes, International Conference on Learning Representations 2014.

[18] M. Wu, N. Goodman, Multimodal Generative Models for Scalable Weakly-Supervised Learning, Advances in Neural Information Processing Systems 2018, 31, 5575–5585.

[19] G. Wu, J. Zhu, J. Yu, L. Zhou, J. Z. Huang, Z. Zhang, Evaluation of Five Methods for Genome-Wide Circadian Gene Identification, Journal of Biological Rhythms 2014, 29 (4), 231–242, 10.1177/0748730414537788.

[20] I. Rauluseviciute, R. Riudavets-Puig, R. Blanc-Mathieu, et al., JASPAR 2024: 20th anniversary of the open-access database of transcription factor binding profiles, Nucleic Acids Research 2024, 52 (D1), D174–D182, 10.1093/nar/gkad1059.

[21] C. E. Grant, T. L. Bailey, W. S. Noble, FIMO: scanning for occurrences of a given motif, Bioinformatics 2011, 27 (7), 1017–1018, 10.1093/bioinformatics/btr064.

[22] K. Kamimoto, B. Stringa, C. M. Hoffmann, K. Jindal, L. Solnica-Krezel, S. A. Morris, Dissecting cell identity via network inference and in silico gene perturbation, Nature 2023, 614 (7949), 742–751, 10.1038/s41586-022-05688-9.

[23] V. A. Huynh-Thu, A. Irrthum, L. Wehenkel, P. Geurts, Inferring Regulatory Networks from Expression Data Using Tree-Based Methods, PLoS ONE 2010, 5 (9), e12776, 10.1371/journal.pone.0012776.

[24] H. Matsumoto, H. Kiryu, C. Furusawa, et al., SCODE: an efficient regulatory network inference algorithm from single-cell RNA-Seq during differentiation, Bioinformatics 2017, 33 (15), 2314–2321, 10.1093/bioinformatics/btx194.

[25] A. A. Ruberto, A. Gréchez-Cassiau, S. Guérin, et al., KLF10 integrates circadian timing and sugar signaling to coordinate hepatic metabolism, eLife 2021, 10, e65574, 10.7554/eLife.65574.

[26] Y. Benjamini, Y. Hochberg, Controlling the False Discovery Rate: A Practical and Powerful Approach to Multiple Testing, Journal of the Royal Statistical Society Series B: Statistical Methodology 1995, 57 (1), 289–300, 10.1111/j.2517-6161.1995.tb02031.x.

[27] A. Pratapa, A. P. Jalihal, J. N. Law, A. Bharadwaj, T. M. Murali, Benchmarking algorithms for gene regulatory network inference from single-cell transcriptomic data, Nature Methods 2020, 17 (2), 147–154, 10.1038/s41592-019-0690-6.

[28] K. Karamveer, E. Moeller, H. Valensi, E.-E. Manful, Y. Uzun, BEAR-GRN: Systematic assessment of single-cell multi-omics-based gene regulatory network inference methods, Nature Communications 2026, 17 (1), 10971, 10.1038/s41467-026-77838-w.

